# Mapping the Proteoform Landscape of Human Cardiac Oxidative Phosphorylation Complexes by Top-Down Proteomics

**DOI:** 10.64898/2026.12.15.774400

**Authors:** Thomas S. Weir, Matthew S. Fischer, Zhan Gao, Holden T. Rogers, Genevieve C. Sparagna, Shelley D. Miyamoto, Carmen C. Sucharov, Ying Ge

## Abstract

Cardiac mitochondria generate the energy required for heart muscle contraction through oxidative phosphorylation (OXPHOS), which is mediated by five multiprotein complexes (Complex I-V), composed of 92 subunits. Despite the critical role of OXPHOS in cardiac function and disease, the proteoform landscape of OXPHOS subunits in human cardiac mitochondria remain poorly characterized. Herein, we employed a streamlined one-dimensional reversed-phase liquid chromatography–tandem mass spectrometry (1D-RPLC-MS/MS)-based top-down proteomics workflow to characterize OXPHOS proteoforms in mitochondria isolated from nonfailing human donors. We detected 73 of the 92 OXPHOS subunits (79%) across all five complexes, including 60 subunits supported by MS/MS identification. These subunits have a broad range of molecular masses (4.9 to 55.2 kDa) and hydrophobicity (GRAVY scores from -1.4 to 0.6). We detected a total of 397 proteoforms, of which 204 proteoforms were characterized by MS/MS or intact mass matching, revealing various post-translational modifications, such as acetylation, methylation, succinylation, and phosphorylation, as well as distinct N-terminal processing events. Notably, we identified proteoforms that differ from UniProt annotations or have not been reported previously. These results establish a proteoform-resolved reference of cardiac OXPHOS subunits and a streamlined top-down proteomics method for studying OXPHOS in health and disease.

## Introduction

Mitochondria are essential metabolic organelles involved in numerous cellular processes, including adenosine triphosphate (ATP) synthesis, the tricarboxylic acid (TCA) cycle, amino acid biosynthesis, and fatty acid oxidation.^1–3^ Oxidative phosphorylation (OXPHOS), the primary mechanism of mitochondrial ATP production, is carried out by five multiprotein complexes: NADH dehydrogenase (Complex I), succinate dehydrogenase (Complex II), cytochrome *bc*_1_ complex (Complex III), cytochrome *c* oxidase (Complex IV), and ATP synthase (Complex V).^4^ These five OXPHOS complexes comprise 92 subunits of the complexes that drive ATP synthesis, of these, 13 are mitochondrially translated, whereas the remainder are nuclear-encoded.^5^ In the heart, mitochondria generate the energy required for heart muscle contraction through oxidative phosphorylation (OXPHOS).^6^ Due to the high energy demands of the heart, mitochondria occupy about one third of the cardiomyocyte volume.^7^ Mitochondrial dysfunction, characterized by decreased OXPHOS output and increased reactive oxygen species (ROS) production, is a hallmark of heart failure.^8–13^ Consequently, cardiac mitochondria have emerged as a potential therapeutic target.^9,10^

Post-translational modifications (PTMs), such as acetylation, phosphorylation, and succinylation, play important roles in regulating mitochondrial protein function.^14–16^ Such modifications can modulate the activity of proteins involved in mitochondrial DNA (mtDNA) maintenance, oxidative phosphorylation (OXPHOS), the TCA cycle, reactive oxygen species (ROS) detoxification, and other metabolic processes.^17^ In addition, many nuclear-encoded mitochondrial proteins contain N-terminal mitochondrial targeting sequences (MTS) that are proteolytically cleaved following import into mitochondria.^2^ Thus, strategies for analyzing the OXPHOS subunits and their PTMs are necessary for a deeper understanding of cardiac mitochondrial function and its role in heart disease and failure.

Top-down proteomics (TDP) analyzes intact proteoforms,^18,19^ the unique protein products of a single gene that take on diverse molecular forms due to post-translational modifications (PTMs), alternative splicing, and genetic mutation,^20,21^ making it a powerful approach for the characterization of OXPHOS proteoforms. Previous TDP studies have demonstrated the utility of TDP on mitochondria.^22,23^ Catherman *et al.* employed gel-eluted liquid fraction entrapment electrophoresis (GELFrEE) coupled to LC-MS/MS to achieve 46% coverage of the OXPHOS subunits from enriched mitochondrial fractions of HeLa S3 cells.^22^ More recently, Ramirez-Sagredo *et al*. identified 30% of the OXPHOS subunits from murine hearts using TDP.^23^ Since these studies focused primarily on membrane proteins and age-related changes in mitochondrial proteins respectively, their coverage and characterization of OXPHOS proteoforms was limited. Moreover, neither study investigated human cardiac mitochondria. Thus, comprehensive characterization of OXPHOS proteoforms in human cardiac mitochondria remains an important unmet need. Herein, we developed a streamlined one-dimensional liquid chromatography (1D-LC)-MS/MS TDP method with data-dependent MS/MS acquisition (DDA) to characterize OXPHOS proteoforms from human mitochondria isolated from nonfailing donor hearts. We detected 73 of the 92 OXPHOS subunits (79%) across all five OXPHOS complexes (Complexes I–V), with 60 subunits (82.2%) identified by MS/MS. In total, we detected 397 OXPHOS proteoforms, of which 204 were characterized with MS/MS or intact mass matching, revealing diverse PTMs, including acetylation, methylation, succinylation, phosphorylation, and oxidation, as well as distinct N-terminal processing events. Notably, we identified proteoforms that differ from existing UniProt annotations or have not been previously reported by TDP. These findings provide a valuable reference for the proteoform landscape of human cardiac OXPHOS subunits and establish a foundation for investigating mitochondrial proteoform alterations in heart disease.

## Experimental Procedures

### Reagents and Consumables

All reagents were purchased from MilliporeSigma (Burlington, MA) unless otherwise noted. Buffers were prepared with water from a Milli-Q system (Millipore, Corp., Billerica, MA). LC-MS grade methanol (MeOH), isopropanol (IPA), and acetonitrile (ACN) were purchased from Fisher Scientific (Fair Lawn, NJ).

### Human Cardiac Tissue Collection

Hearts from three adult donors with no history of heart disease were obtained from the University of Wisconsin-Madison Organ and Tissue Donation-Surgical Recovery and Preservation Service.^24,25^ After dissection at 4 °C, the tissue was flash frozen in liquid nitrogen and stored at -80 °C. The UW-Madison Institutional Review Board approved the procedures for the collection of human donor heart tissues. The human studies reported here abide by the Declaration of Helsinki principles.

### Mitochondrial Protein Extraction from Human Heart Tissue

Mitochondrial isolation and protein extraction were adapted from previously published protocols.^23^ Briefly, human heart tissue (100 mg equivalent) was washed and minced in ice-cold Isolation Buffer [300 mM sucrose, 10 mM 4-(2-hydroxyethyl)-1-piperazineethanesulfonic acid (HEPES, pH = 7.4), 200 µM ethylenediaminetetraacetic acid (EDTA), 10 mM L-methionine, and 5 mM Tris(2-carboxyethyl)phosphine (TCEP)]. A 0.25% trypsin-EDTA solution was added to the tissue (1:1000 trypsin:tissue by mass), then it was mildly digested for 10 min at 4 °C on a tube rotator to extract the interfibrillar mitochondria embedded in the myofibrils. The reaction was quenched with an equivalent volume of Quench Buffer (0.1% bovine serum albumin (BSA), 0.3 mg/mL trypsin inhibitor from soybean, and 1× Halt Protease and Phosphatase Inhibitor Cocktail in Isolation Buffer). The tissue was homogenized with a Polytron electric homogenizer, and the homogenate was centrifuged for 10 min at 800 × *g* and 4 °C. The resulting supernatant was decanted and centrifuged for 10 min at 8,000 × *g* and 4 °C. The pellet was resuspended and washed twice with Washing Buffer (1x Halt Protease and Phosphatase Inhibitor Cocktail in Isolation Buffer), followed by centrifugation for 10 min at 8,000 × *g* and 4 °C after each wash. The final washed pellet of isolated mitochondria was resuspended in the Final Isolated Storage Buffer (100 µM Sodium Butyrate, 1 µM Nicotinamide, and 1× Halt Protease and Phosphatase Inhibitor Cocktail in Isolation Buffer). A Bradford protein assay was used to determine the protein concentration. The isolated mitochondria were flash frozen in liquid nitrogen and stored at -80 °C until protein extraction.

The mitochondria were lysed in a 0.1% n-dodecyl-β-D-maltoside (DDM) Lysis Buffer (20 mM HEPES (pH = 7.4), 150 mM KCl, 10 mM MgCl_2_·6H_2_O, 1 mM phenylmethylsulfonyl fluoride (PMSF), 10 mM _L_-methionine, 5 mM TCEP, 0.2 mM EDTA, and 1× Halt Protease and Phosphatase Inhibitor Cocktail) via sonication in ice-cold water for 10 min at 4 °C. The lysate was centrifuged for 30 min at 21,100 x g and 4 °C. The supernatant was prepared for MS analysis with a methanol/chloroform/water precipitation, as described previously.^26^ Briefly, on ice, 400 µL of lysate was mixed thoroughly with 400 µL of MeOH, followed by 100 µL of chloroform. After centrifuging the mixed sample for 10 min at 18,000 × g and 4 °C, a pellet emerged at the interface of the biphasic mixture. The top layer was removed, 400 µL of MeOH was added, and the sample was gently mixed and centrifuged again under the same conditions, which pelleted the protein at the bottom of the tube. The pellet was washed twice with 400 µL of MeOH and centrifuged again under the same conditions. The clean pellet was resolubilized with a minimal volume of ice-cold 80% formic acid and diluted to 5% formic acid with 10:10:80 (v/v/v) IPA:ACN:water. A Bradford protein assay was used to determine the final resolubilized mitochondrial protein concentration. Samples were filtered through a 0.22 µm centrifugal filter for 10 min at 10,000 × g and 4 °C before aliquoting into LC-MS vials.

### Top-Down Proteomics Data Acquisition

Online top-down LC-MS/MS was performed using an ACQUITY M-Class ultra-performance LC system (Waters) coupled to a maXis II quadrupole time-of-flight (Q-ToF) mass spectrometer (Bruker Daltonics). For each sample, 3 µg of protein was injected onto a home-packed column (500 µm inner diameter) containing HALO C4 resin with 2.7 µm particles and 1000 Å pore size from Advanced Materials Technologies (Wilmington, DE) maintained at 60 °C. The mobile phases consisted of 0.2% formic acid in water (mobile phase A) and 0.2% formic acid in ACN (mobile phase B). Proteins were separated at 24 µL/min with a gradient of 10-53% mobile phase B over 50 min, 53-95% over 5 min, and re-equilibration at 10% B for 5 min. Instrument reproducibility and linearity were assessed with triplicate injections of a sample prepared as described above and a loading curve between 1 and 3 µg (**Supplemental Figs. S1, S2**).

The source conditions on the maXis Q-ToF were as follows: end plate offset: 500 V, capillary voltage: 4500 V, nebulizer gas: 1.0 Bar, dry gas: 5.0 l/min, dry temp: 220 °C. Data-dependent autoMS/MS acquisition was performed for each sample. MS1 spectra were acquired from 500-3000 *m/z* at 1 Hz. The three most intense precursors were fragmented by collisionally-activated dissociation (CAD) with an active exclusion after 4 spectra and released after 2 min. MS/MS isolation and fragmentation parameters are shown in **Supplemental Table S1**.

### Data Analysis

Raw MS spectra were analyzed with Compass DataAnalysis v4.3 (Bruker Daltonics). Monoisotopic masses of proteins < 40 kDa were assigned with the Sophisticated Numerical Annotation Procedure (SNAP) algorithm, while the average masses of proteins > 40 kDa were assigned with the Sum Peak algorithm. MS spectra were deconvoluted with Maximum Entropy at resolving powers 60,000 (< 40 kDa) and 10,000 (> 40 kDa). The count of total proteoforms was determined by extracting the deconvoluted mass list of known subunits and their surrounding signals in Compass DataAnalysis. MS/MS spectra were deconvoluted with eTHRASH and validated in MASH Native v1.2, which was also used to generate theoretical isotope fit profiles for MS and MS/MS spectra and MS/MS fragmentation sequence tables.^27^ For automated protein identification, the raw *.d files were converted to *.mzML with ProteoWizard 3.0.23170 MSConvert with Peak Picking. The *.mzML files were then deconvoluted using TopFD v1.8.1 [maximum charge = 30, maximum mass = 40 kDa, m/z error: 0.02, EScore cutoff = 0.1, MS1 S/N ratio: 3, MS2 S/N ratio: 1, default m/z precursor window: 3]. The results were finally searched against a FASTA of the UniProtKB/Swiss-Prot reviewed human proteome with TopPIC v1.8.1 [EValue cutoff = 0.01, mass error tolerance = 10 ppm, maximum mass shift = ± 500 Da, a maximum of 1 of the following variable PTMs: oxidation, acetylation, methylation, dimethylation, and phosphorylation].^28^ Proteoforms with MS/MS fragmentation unidentified via TopPIC, including all proteins > 40 kDa, were manually identified in MASH Native v1.2. Unfragmented proteins were detected and putatively identified by matching intact masses (± 10 ppm) to a theoretical library of previously identified proteoforms with MS/MS or theoretical subunit masses generated from UniProt sequences, including known PTMs. Cryo-EM structures (PDB: 9TI4, 8GS8, 9HZL, 5Z62, and 8H9S for Complex I-V respectively) were visualized in PyMOL v3.1.7.2.

## Results

### A Streamlined and Reproducible LC-MS/MS Workflow for OXPHOS Proteoform Characterization

To enable comprehensive characterization of human cardiac OXPHOS proteoforms, we employed a streamlined top-down proteomics workflow integrating mitochondrial isolation, protein extraction, 1D-LC-MS/MS analysis, and proteoform identification and characterization (**Fig. 1**). Given the complexity of the cardiac proteome and the diverse physicochemical properties of OXPHOS subunits, mitochondrial isolation reduces sample complexity and enriches OXPHOS proteins prior to LC-MS/MS analysis. Cardiac mitochondria were isolated from left ventricular tissues of three adult human donors (n=3) with no history of heart disease (**Fig. 1.1, Supplemental Table S2**), by differential centrifugation using a protocol adapted from Ramirez-Sagredo *et al*.^23^ (**Fig. 1.2**). To facilitate the extraction of both soluble and membrane-associated mitochondrial proteins, isolated mitochondria were lysed by sonication in a buffer containing 0.1% n-dodecyl-β-D-maltoside (DDM), followed by methanol–chloroform–water (MCW) precipitation to remove detergent and other MS-incompatible components. Subsequent protein resolubilization yielded 64 ± 19 µg (mean ± SD) of final protein from 100 mg of heart tissue (**Fig. 1.3, Supplemental Table S3**).

**Figure 1.**
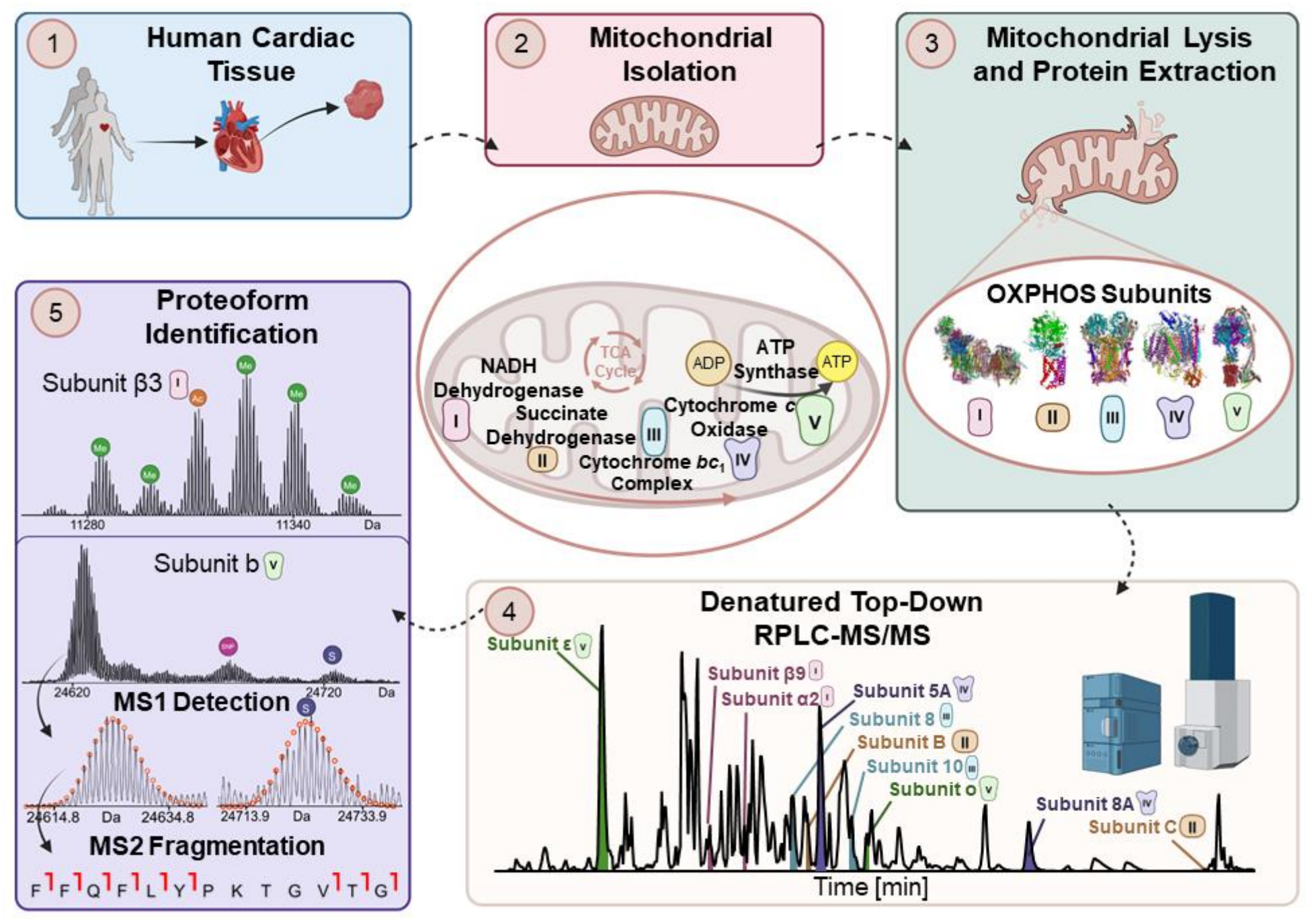
A streamlined top-down LC-MS/MS workflow for comprehensive characterization of human cardiac OXPHOS proteoforms. (1-2) Mitochondria were isolated via differential centrifugation from human heart tissue. (3) Mitochondria were lysed and the OXPHOS complexes were extracted. (4) Separation and analysis of OXPHOS subunits from each complex and their proteoforms in a single LC-MS run. (5) Proteoform detection and characterization by intact mass matching and MS/MS fragmentation. The central schematic depicts ATP synthesis by oxidative phosphorylation in mitochondria by the five complexes.

The extracted mitochondrial proteins were directly analyzed by TDP with RPLC-MS/MS (**Fig. 1.4**). Using only 3 µg of mitochondrial protein per injection, OXPHOS subunits and their proteoforms from all five complexes were separated and analyzed in a single LC-MS/MS run under denaturing conditions without additional offline prefractionation. The combination of high-resolution intact-mass measurements and MS/MS fragmentation, with automated database searching and manual spectral interpretation, enabled extensive identification of OXPHOS subunits and characterization of their proteoforms (**Fig. 1.5**). Intact-mass matching further enabled putative assignments of proteoforms for which MS/MS fragmentation data were unavailable.

The analytical reproducibility and linearity of the LC-MS/MS workflow were assessed through replicate injections and protein loadings ranging from 1 to 3 µg (**Supplemental Figs. S1, S2**). Comparison across the three biological replicates showed minimal donor-to-donor variability in the relative abundances of proteoforms across subunits from OXPHOS complexes (**Supplemental Fig. S3**). Moreover, RPLC retention times and intensities were also consistent across donors with high-resolution separation of the identified subunits (**Supplemental Fig. S4-S8**). Hence, these results demonstrate this streamlined top-down LC-MS/MS workflow enables reproducible characterization of human cardiac OXPHOS proteoforms with minimal protein requirements and without extensive protein prefractionation.

### Complex I: Alternative N-Terminal Processing, Histidine Methylation, and Acyl Carrier Protein Modification

NADH Dehydrogenase (Complex I) is the largest OXPHOS complex (∼1 MDa) containing nearly half of all OXPHOS subunits. Complex I catalyzes the oxidation of NADH to NAD^+^, reduction of ubiquinone to ubiquinol, and the translocation of four H^+^ across the inner mitochondrial membrane.^29^ Based on their nomenclature and structural organization, Complex I subunits were grouped into iron-sulfur proteins (**Fig. 2a**), α-subcomplex subunits (**Fig. 2b**), flavoproteins (**Fig. 2c**), β-subcomplex subunits **Fig. 2d**), and oxidoreductase chains, and three additional subunits (**Fig. 2e**). **Fig. 2** summarizes detected Complex I subunits, the proteoform landscape, and their structural location within the complex.

**Figure 2.**
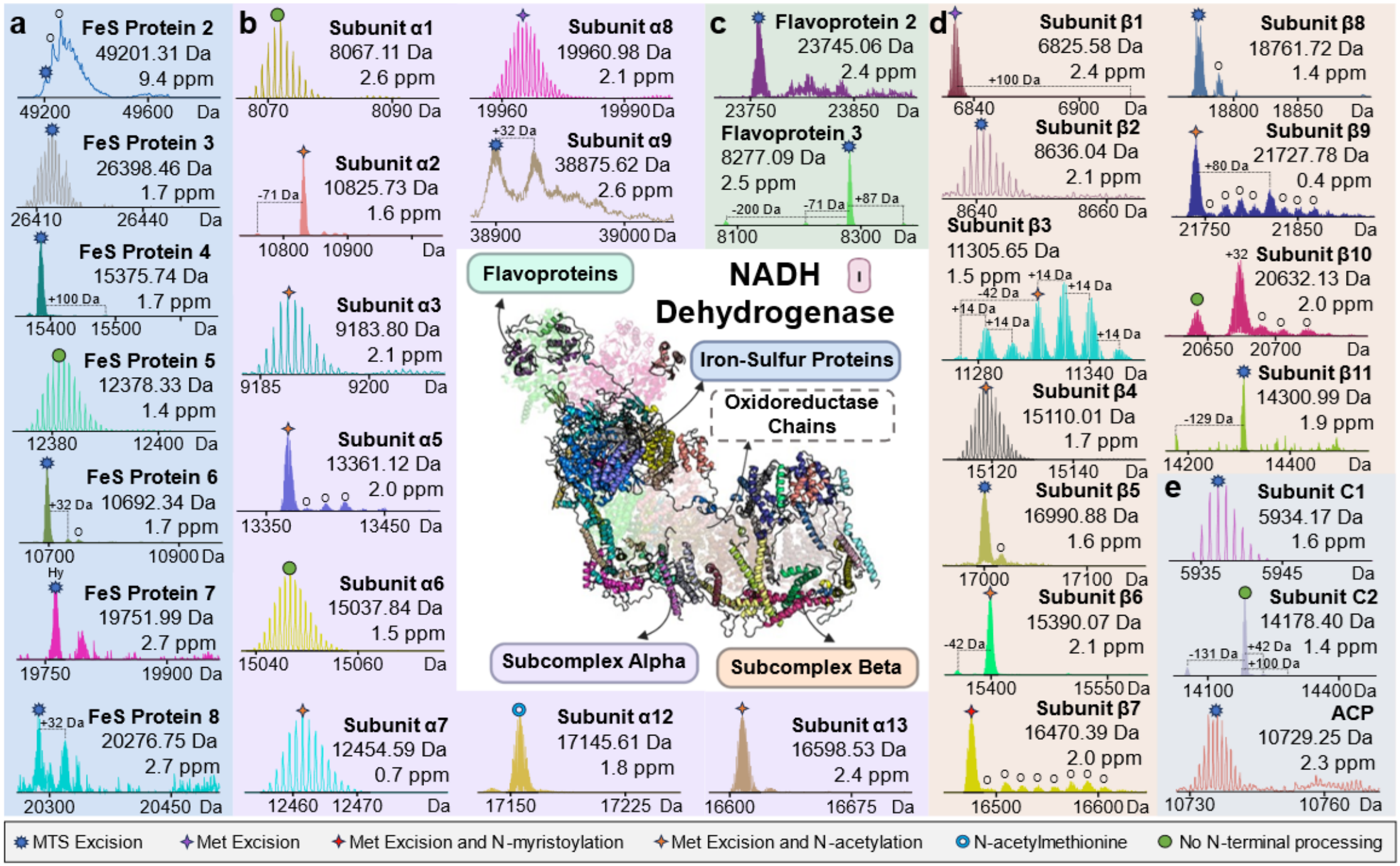
Proteoform landscape of human cardiac mitochondrial complex I (NADH Dehydrogenase). Representative mass spectra of iron-sulfur proteins (blue), alpha subcomplex (purple), flavoproteins (green), beta subcomplex (orange), and unassigned subunits (gray) are shown. The detected subunits are highlighted in the central Cryo-EM structure (PDB: 9TI4), whereas undetected subunits are shown as transparent. None of the mitochondrially encoded oxidoreductase chains in Complex I were detected. Experimental monoisotopic masses for proteins smaller than 40 kDa and average masses for proteins larger than 40 kDa with ppm error are noted for each detected subunit. “Met” denotes N-terminal methionine, “o” denotes oxidation, and “Hy” denotes hydroxylation. Annotated mass shifts are consistent with the retention of an N-terminal serine (+87 Da), loss of an N-terminal alanine (−71 Da), loss of N-terminal alanine and glutamic acid (−200 Da), loss of a glutamic acid (−129 Da), succinylation (+100 Da), methylation (+14 Da), and gain (+42 Da) or loss (−42 Da) of acetylation.

Complex I subunits showed a variety of N-terminal processing, including MTS excision, Met excision, Met excision with N-acetylation, N-acetylmethionine, or no N-terminal processing. Subunit β7 (P17568) uniquely exhibited initiator Met excision and N-myristoylation,^30^ with additional mass shifts consistent with oxidation. Additionally, flavoprotein 3 (P56181-1), subunit α2 (O43678-1), and subunit β11 (Q9NX14-1) had detected mass shifts consistent with alternative terminal processing. For flavoprotein 3, mass shifts of +87, −71, and −200 Da were consistent with the retention of an additional serine residue, the loss of an N-terminal alanine, and the loss of both N-terminal alanine and glutamic acid residues, respectively. Similarly, subunits α2 and β11 exhibited mass shifts of -71 Da and -129 Da consistent with loss of N-terminal alanine and glutamic acid from either the N- or C-terminus respectively. Flavoprotein 3 and subunit β11 undergo MTS cleavage, whereas subunit α2 undergoes an N-terminal Met excision only (**Fig. 2**). Because the N-terminal alanine on subunit α2 is acetylated, the -71 Da species was consistent with the loss of an N-terminal alanine, but retention of the N-terminal acetylation.

In addition to alternative N-terminal processing, several Complex I subunits exhibited intact mass shifts consistent with canonical modifications. For example, FeS protein 4 (O43181), subunit β1 (O75438-1), and subunit C2 (O95298-1) each had proteoforms with a +100 Da mass shift, consistent with succinylation, and subunit C2 also had a +42 Da mass shift consistent with acetylation. Both N-terminally acetylated and non-acetylated proteoforms were detected for subunits β3 (O43676) and β6 (O95139-1).

Subunit β3 exhibits a series of mass shifts consistent with histidine methylations on an N-terminal HxHxHxHxH motif mediated by METTL9 as reported previously.^31^ Unmethylated and mono-, di-, and trimethylated forms were detected for both the acetylated and non-acetylated proteoforms, although a non-acetylated trimethylated species (+42.047 Da) cannot be distinguished from an acetylated unmethylated species (+42.011 Da) when they co-elute. Subunit β9 (Q9Y6M9) had a series of +16 Da modifications consistent with oxidation, but the +80 Da species was disproportionately abundant, which may reflect coexisting phosphorylation (isobaric with five oxidations). FeS protein 2 (O75306-1), subunit α5 (Q16718-1), and subunit β7 also had a series of +16 Da modifications, which are consistent with oxidation, although hydroxylation cannot be completely excluded as the cause of these mass shifts. FeS protein 7 (O75251-1), which is known to be hydroxylated at Arg73 for proper Complex I function,^32^ was detected only with a +16 Da mass shift (**Fig 2**).

Another notable finding was the detection of a modified acyl carrier protein (ACP, O14561). ACP was identified by TopPIC MS/MS database searching with an observed intact mass 566 Da higher than the theoretical mass calculated from the UniProt primary sequence. ACP was known to undergo 4’-phosphopantetheinylation (4’-PP) on Ser44 of the mature protein, to which C14 and C16 3-ketoacyl-chains are attached.^33^ Based on the experimental intact mass of 10,729.25 Da and a mass error of 2.3 ppm, we putatively assigned this proteoform to ACP bearing a 4′-phosphopantetheine-linked C14 3-ketoacyl chain (**Supplemental Fig. S9**). This assignment was consistent with the previously proposed structure and provided better agreement with the experimental intact mass than the initial TopPIC assignment (**Supplemental Table S4**). The corresponding C16-containing proteoform was not detected under our experimental conditions, likely due to its low abundance.

### Complexes II and III: A Revised MTS Cleavage and an Unexpected -16 Da Shift on the Retained Subunit Rieske MTS

Succinate dehydrogenase (Complex II) and cytochrome *bc*_1_ complex (Complex III) contain the fewest unique subunits of the OXPHOS complexes, with 4 and 11 subunits respectively. Complex II links the TCA cycle and OXPHOS by oxidizing succinate to fumarate and transferring electrons to ubiquinone via its FAD cofactor. Unlike the other respiratory chain complexes, Complex II does not translocate protons (H^+^) across the inner mitochondrial membrane.^34^ Complex III catalyzes the oxidation of ubiquinol and electron transfer to cytochrome *c*, coupled with translocation of 4H^+^ across the inner mitochondrial membrane.^34^ Summaries of the proteoform landscape for Complex II and III are presented in **Fig. 3 and 4a** respectively. All the detected Complex II subunits exhibited N-terminal MTS excision, whereas Complex III subunits presented diverse N-terminal processing events including MTS excision, N-terminal Met excision, Met excision with N-acetylation, N-acetylmethionine, or no N-terminal processing.

**Figure 3.**
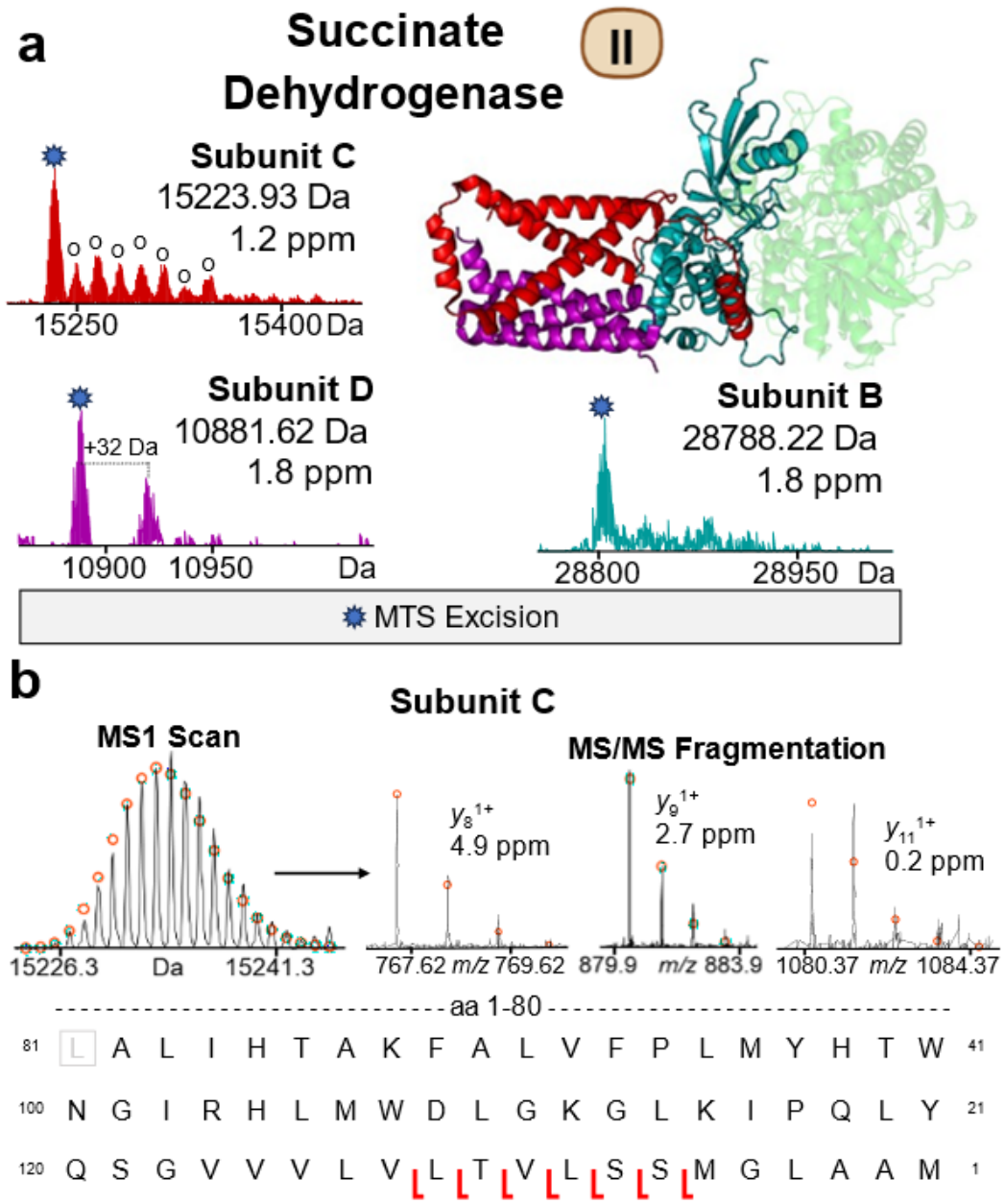
Detection of Complex II (Succinate Dehydrogenase) subunits from mitochondria isolated from human heart tissue. **(a)** Representative deconvoluted mass spectra of detected Complex II subunits. The detected subunits are highlighted in the central Cryo-EM structure (PDB: 8GS8), whereas undetected subunits are shown as transparent. Experimental monoisotopic masses with ppm error are noted for each detected subunit. “o” denotes oxidation. **(b)** Representative raw deconvoluted MS spectrum of Subunit C with isotopic fitting and example fragment ions and the corresponding fragmentation map of known cleavage sites from identified fragments. The theoretical isotopic distributions are indicated by red circles.

**Figure 4.**
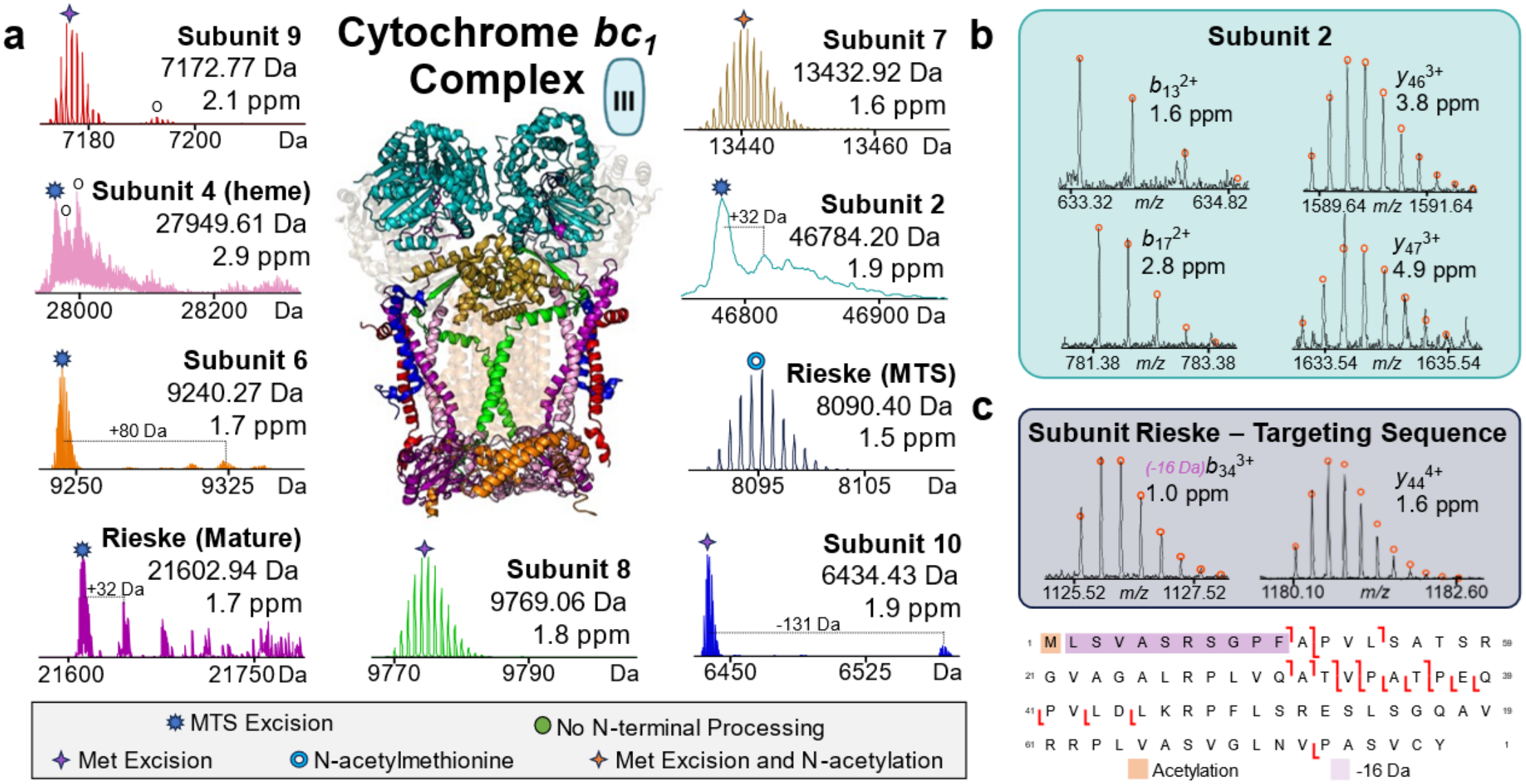
Detection of Complex III (Cytochrome *bc*_1_ Complex) subunits from mitochondria isolated from human heart tissue. **(a)** Representative spectra of detected subunits from Complex III are shown. The detected subunits are highlighted in the central Cryo-EM structure (PDB: 9HZL) whereas the undetected subunits are shown as transparent ones. Experimental monoisotopic masses for proteins smaller than 40 kDa and average masses for proteins larger than 40 kDa with ppm error are noted for each detected subunit. “Met” denotes N-terminal methionine, “o” denotes oxidation, “+80 Da” and “-131 Da” are consistent with phosphorylation and N-terminal Met excision. **(b)** Representative raw MS spectrum of Subunit 2 (46.8 kDa) and fragment ions. **(c)** Representative MS/MS fragment ions and corresponding fragmentation map localizing an unexpected −16 Da mass shift to the N-terminal region of the cleaved Rieske-MTS.

In Complex II, subunit C (Q99643-1) was identified by C-terminal MS/MS fragmentation, but the intact mass was consistent with a proteoform lacking the N-terminal leucine of the mature protein annotated in UniProt, suggesting an alternative MTS cleavage site immediately following this leucine (**Fig. 3b**). In Complex III, subunit 2, a 46.8 kDa protein, had sufficient fragmentation for identification (**Fig. 4b, Supplemental Fig. S10**). Additionally, subunit C was detected with a series of +16 Da modifications, consistent with oxidation, although hydroxylation cannot be excluded. In Complex III, subunit 4, or cytochrome c1 heme protein (P08574), was detected with a mass consistent with the primary sequence plus a covalently attached 615.17 Da *c*-type heme group, as previously described.^35^ Subunit 4 also was detected with a series of +16 Da modifications, which are consistent with oxidation, although hydroxylation could not be excluded. A proteoform of subunit 6 was detected as +80 Da to the unmodified proteoform consistent with phosphorylation. For subunit 10 (O14957), the predominant proteoform was -131 Da to the theoretical mass, consistent with N-terminal Met excision, whereas a less abundant proteoform was consistent with N-terminal Met retention (**Fig. 4a**).

Of particular interest was the subunit Rieske (P47985), which requires MTS cleavage for proper insertion into Complex III, but uniquely, the cleaved MTS remains associated with the mature complex.^36,37^ Both fragments, hereafter termed “MTS” and “mature protein” for clarity, were detected. The MTS was confirmed by MS/MS, whereas the mature protein was detected by matching its intact mass to the theoretical mass.

The excised MTS of the Rieske subunit is predicted to have a mass of 8,106.40 Da based on the annotated sequence with N-terminal acetylation. Interestingly, the predominant proteoform detected in all three donors had a mass of 8,090.40 Da,^38^ consistent with an unexpected −16 Da mass shift relative to the predicted mass, whereas the expected 8,106.40 Da proteoform was detected only at a lower abundance in donor 1 (**Supplemental Fig. S11**). Fragmentation localized the -16 Da shift to the N-terminal region (**Fig. 4c**). Plausible explanations for this shift include a serine-to-alanine, phenylalanine-to-methionine, and leucine-to-proline substitutions. Of these, serine-to-alanine (-15.99 Da) appears most plausible, as it yielded the lowest mass errors (ppm) for the corresponding *b*-type fragment ions. (**Fig. 4c**). However, we cannot exclude the possibility of a different modification accounting for this shift.

### Complex IV: Isoform Diversity and Alternative N-terminal Processing

Cytochrome *c* oxidase (Complex IV) functions in OXPHOS by oxidizing cytochrome *c*, reducing O_2_ to water, and pumping 2H^+^ across the inner mitochondrial membrane.^29^ Complex IV contains subunits with isoforms that are differentially expressed in tissues (6A1/6A2 (P12074/Q02221) and 7A1/7A2 (P24310/P14406)).^39^ Although heart-type isoforms are generally considered to be preferentially expressed in adult heart and skeletal muscle,^40^ we detected both liver-type (6A1 and 7A2) and heart-type (6A2 and 7A1) isoforms in human cardiac mitochondria, revealing greater isoform diversity in cardiac Complex IV subunits. F**ig. 5a** summarizes the proteoform landscape of the detected Complex IV subunits.

**Figure 5.**
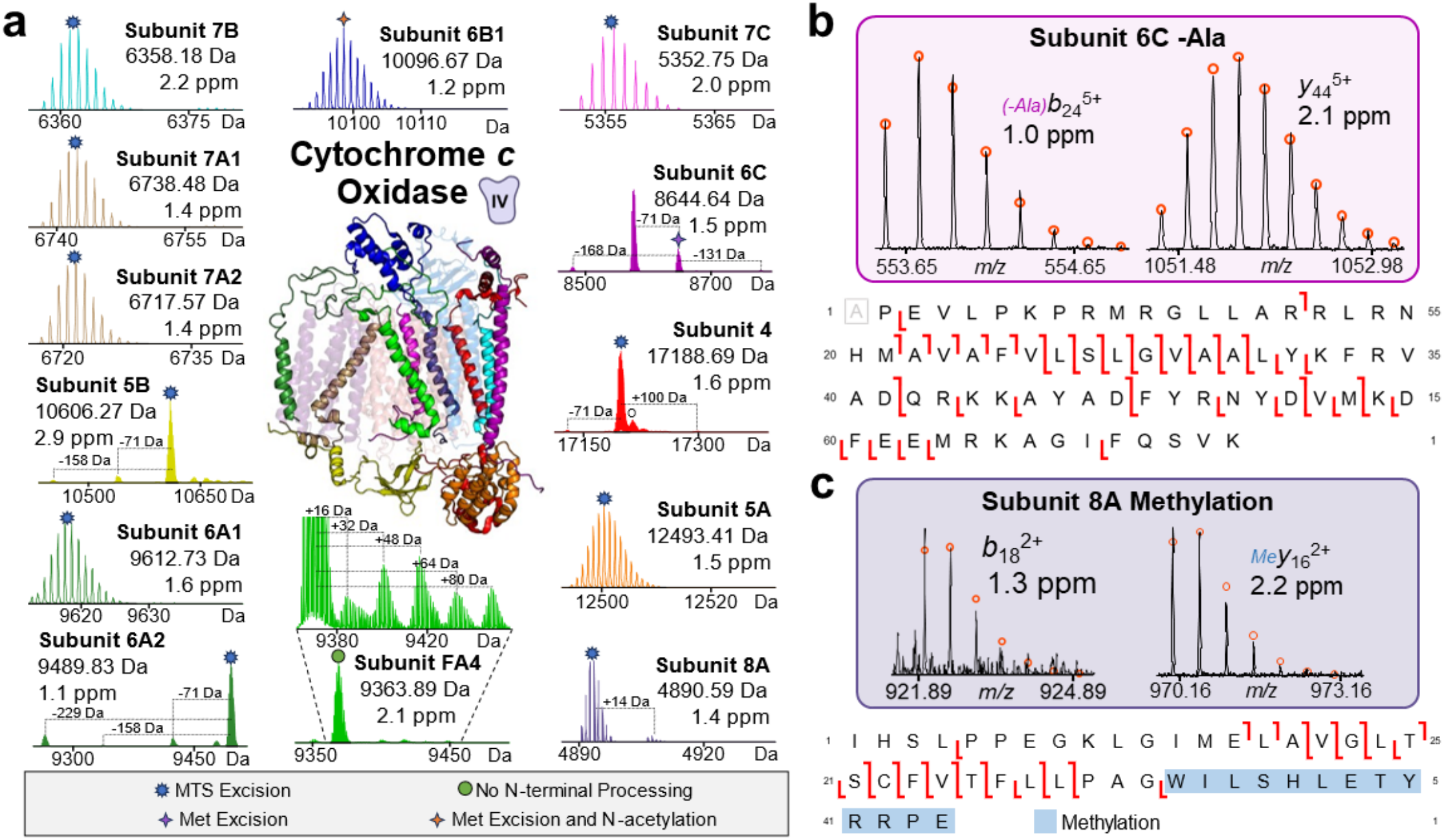
Proteoform Landscape of Complex IV (Cytochrome *c* Oxidase) subunits from mitochondria isolated from human heart tissue. **(a)** Representative deconvoluted mass spectra of detected subunits from Complex IV. The bolded subunits in the central Cryo-EM structure (PDB: 5Z62) are detected, whereas the transparent ones are not detected. Experimental monoisotopic masses with ppm error are noted for each detected subunit. “Met” denotes N-terminal methionine and “o” denotes +16 Da oxidation. Annotated mass shifts are consistent with the loss of N-terminal alanine (-71 Da), alanine and serine (-158 Da), alanine, serine, and alanine (-229 Da), N-terminal methionine (-131 Da), and alanine and proline (-168 Da), as well as methylation (+14 Da), and succinylation (+100 Da). **(b)** Representative fragment ions of Subunit 6C and the sequence table to support loss of N-terminal alanine. **(c)** Representative fragment ions and the corresponding fragmentation map supporting a methylation of Subunit 8A to the C-terminus.

N-terminal processing for detected subunits in Complex IV include MTS excision, initiator Met excision with or without N-terminal acetylation, or no N-terminal processing. Several subunits also exhibited mass shifts consistent with alternative N-termini. Subunits 4 (P13073), 5B (P10606), and 6A2 contained a -71 Da shift consistent with loss of N-terminal alanine. Subunit 5B presented an additional -158 Da shift for the loss of N-terminal alanine and serine, and subunit 6A2 exhibited -71, -158, and -229 Da mass shifts consistent with the sequential loss of N-terminal alanine, serine, and alanine. All of these three subunits contain MTSs suggesting these shifts may arise from alternative MTS cleavage.

Subunit 6C (P09669) undergoes Met excision, but the most abundant proteoform exhibited an additional loss of N-terminal alanine (-71 Da), supported by MS/MS fragmentation (**Fig. 5b**). While the most abundant proteoform of subunit 6C had an N-terminal Met cleavage, the less abundant proteoform was consistent with N-terminal Met retention (**Fig. 5a**). Another proteoform exhibited a -168 Da mass shift consistent with loss of N-terminal alanine and proline. Relatively few canonical PTMs were detected among Complex IV subunits, including +100 Da consistent with succinylation on subunit 4, +80 Da possibly reflecting phosphorylation on subunit FA4 (O00483), and +14 Da consistent with methylation on subunit 8A (P10176) (**Fig. 5a**). Although phosphorylation of subunit FA4 was identified with MS/MS with TopPIC (**Supplemental Table S4**), this assignment could not be confirmed by manual spectral validation. Subunit FA4 also exhibited a series of mass shifts (+16, +32, +48, +64, and +80 Da) consistent with successive oxidation events (**Fig. 5a**), although other modifications cannot be excluded. Methylation of subunit 8A was localized to the C-terminal side of the protein by MS/MS fragmentation (**Fig. 5c**).

### Complex V: Succinylation, Sequence Variants, and N-Formylmethionine (N-fMet)

ATP Synthase (Complex V) is the final complex in the OXPHOS system. It allows H^+^ to flow down its electrochemical gradient, converting that energy into mechanical rotation that drives ATP synthesis from ADP and inorganic phosphate.^29^ The detected subunits ranged from approximately 6 to 55 kDa and included both membrane-associated to matrix-localized subunits. The proteoform landscape of the detected subunits in Complex V is demonstrated in **Fig. 6a**. The detected subunits exhibited diverse N-terminal processing patterns, including MTS excision with or without N-pyroglutamate, Met excision with or without N-acetylation, N-formylmethionine (N-fMet), or no N-terminal processing. The predominant proteoform for subunit β (P06576) exhibited +71 Da mass shift relative to the expected mature protein, consistent with an additional N-terminal alanine and suggesting an alternative MTS cleavage site (**Supplemental Fig. S12**). Subunit γ (P36542-2) contained a low abundant proteoform with a +131 Da mass shift consistent with an additional N-terminal methionine, which is annotated in UniProt as the C-terminal residue on the MTS. Additionally, subunit F6 (P18859-1) exhibited a less abundant proteoform with a -115 Da mass shift consistent with loss of N-terminal asparagine. Subunit k (Q96IX5), which was identified by MS/MS in this study, but absent in the Cryo-EM structure,^41^ had a species with a -172 Da mass shift consistent with loss of alanine and threonine. Considering threonine is the C-terminal residue and alanine occupies both the first and penultimate positions, the shift could reflect loss of the C-terminal Ala-Thr dipeptide or the N-terminal alanine plus C-terminal threonine.

**Figure 6.**
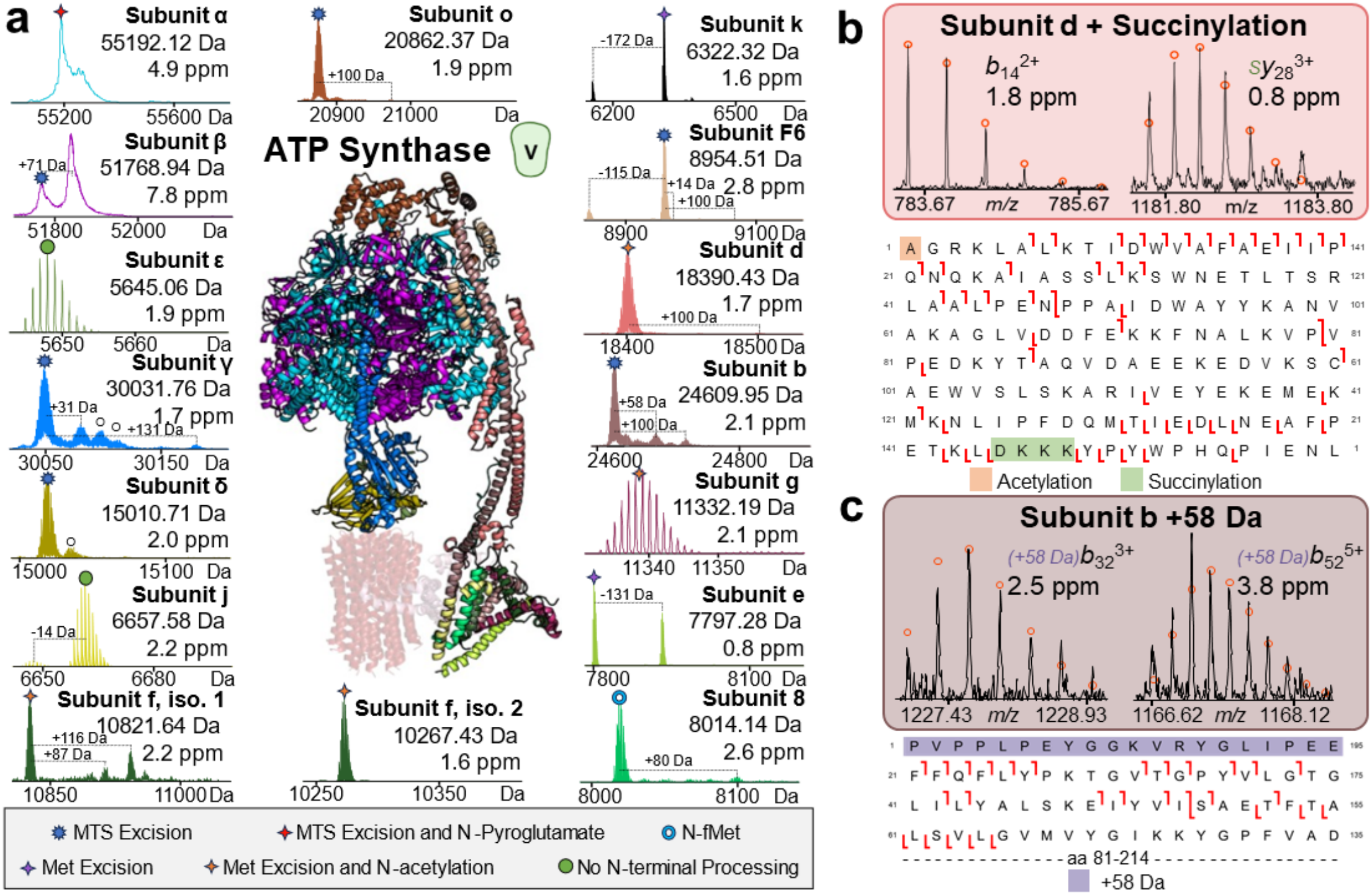
Proteoform landscape of Complex V (ATP Synthase) subunits in human cardiac mitochondria. **(a)** Representative deconvoluted mass spectra of detected subunits from Complex V are shown. The bolded subunits in the central Cryo-EM structure (PDB: 8H9S) are detected, whereas the transparent ones are not detected. Subunit k is identified, but is not present in the Cryo-EM structure. Experimental monoisotopic masses for proteins smaller than 40 kDa and average masses for proteins larger than 40 kDa with ppm error are noted for each detected subunit. “Met” denotes N-terminal methionine, “o” indicates oxidation, and “N-fMet” denotes formylated N-terminal methionine. Annotated mass shifts are consistent with an additional N-terminal alanine (+71 Da), an additional N-terminal methionine (+131 Da), an excised N-terminal methionine (-131 Da), a putative amino acid substitution (-14 Da), succinylation (+100 Da), loss of alanine and threonine (-172 Da), methylation (+14 Da), and phosphorylation (+80 Da). The +58 Da shift remains unassigned. **(b)** Representative MS/MS spectra of Subunit b with an unassigned +58 Da mass shift and supporting fragment ions. **(c)** Representative fragment ions and fragmentation map supporting a succinylation of Subunit d.

Subunits o (P48047), F6, d (O75947-1), and b (P24539) showed +100 Da mass shifts consistent with succinylation. MS/MS fragmentation of the succinylated proteoform of subunit d localized the modification to a region containing several lysine residues near the C-terminus (**Fig. 6c**). Additionally, subunit 8 (P03928) showed a +80 Da mass shift consistent with phosphorylation, and subunit F6 a +14 Da mass shift consistent with methylation. Subunit e (P56385) exhibited substantial initiator Met retention showing nearly equal abundances of the Met-retained and Met-cleaved proteoforms. The N-terminus of subunit α (P25705-1) is blocked by the N-terminal glutamine becoming pyroglutamate, resulting in a -17 Da mass shift due to the loss of ammonia.^42^ The fragmentation supporting this mass shift from the expected sequence is shown in **Supplemental Fig. S13**.

Several mass shifts remain unassigned: +57.9873 Da (+58 Da) on subunit b (P24539), +87.0333 Da (+87 Da) and +116.0092 Da (+116 Da) on subunit f isoform 1 (P56134-1), and +30.9806 Da (+31 Da) on subunit γ. MS/MS fragmentation of the +58 Da proteoform of subunit b localized the mass shift to the N-terminal region (Fig. 6b), and the corresponding extracted ion chromatogram (EIC) peak areas were only slightly smaller than those of the unmodified proteoform in all three donors (Supplemental Fig. S14). Possible explanations for this mass shift include lysine-to-tryptophan (+57.9844 Da) or glycine-to-aspartic acid (+58.0055 Da) substitutions, a combination of acetylation and oxidation (+58.0055 Da), or carboxymethylation (+58.0055 Da). Notably, the region to which the mass shift was localized contains a single lysine residue (K11 of the mature protein), representing a potential site of lysine-to-tryptophan substitution or carboxymethylation (Fig. 6b). Although the experimentally measured mass shift is in closest agreement with a lysine-to-tryptophan substitution, alternative assignments cannot be excluded based on the available fragmentation data. Additionally, the +87 Da proteoform of subunit f could arise from alternative terminal processing involving retention of an additional serine residue (+87.0320 Da) or a valine-to-tryptophan substitution (+87.0109 Da), whereas the +116 Da mass shift is consistent with a combination of succinylation and oxidation (+116.0110 Da). The +31 Da proteoform of subunit γ could be consistent with proline to glutamine (+31.01 Da) or lysine (+31.04 Da) substitutions. Further MS/MS characterization is needed to establish the identities of these proteoforms. Furthermore, in donors 1 and 2, a -14 Da mass shift was detected on subunit j (P56378-1), with the EICs of the expected mass and modified proteoforms being roughly equal in intensity, consistent with possible heterozygosity. MS/MS fragmentation of the -14 Da proteoform localized the mass shift to three amino acid residues in which either lysine-to-asparagine (-14.05 Da) or isoleucine-to-valine (-14.02 Da) single nucleotide polymorphisms (SNP) could account for this shift (**Supplemental Fig. S15**). These data support an SNP in donors 1 and 2, with an I9V variant having been previously reported.^22,38^

Finally, the predominant proteoform of subunit 8 (P03928) in all three donors exhibited a +27.97 Da mass shifts relative to the theoretical mass from the UniProt primary sequence. MS/MS fragmentation localized this mass shift to the N-terminal methionine, consistent with formylation (**Supplemental Fig. S16**). Subunit 8 is mitochondrially-encoded and mitochondrial translation initiates with N-fMet.^43^ It has previously been identified with N-fMet in bovine hearts,^44^ and another mitochondrially encoded OXPHOS subunit, Complex IV subunit 1, is known to retain its N-fMet in the mature complex.^45^ Our results demonstrate that the predominant proteoform of subunit 8 in human cardiac mitochondria retains N-fMet, a modification not reflected in the current UniProt annotation.

### Summary of OXPHOS Coverage and Proteoform Characterization

Here we demonstrate that the streamlined 1D RPLC-MS/MS-based TDP is an effective approach to achieve high coverage of OXPHOS subunits (**Fig. 7a**). Across the three biological replicates, we detected 75%-88% of the subunits within each OXPHOS complex, with 79% (73 of 92 subunits) overall coverage of the total OXPHOS system (**Fig. 7b, Supplemental Table S5**). The detected OXPHOS subunits spanned a broad molecular mass range (4.9-55.2 kDa), with the majority having molecular masses below 20 kDa and negative grand average of hydropathy (GRAVY) scores, indicative of overall hydrophilicity (**Fig. 7c**).^18^ Of the subunits smaller than 40 kDa with negative GRAVY scores,^46^ we detected all but one. Notably, we also detected seven subunits with a positive GRAVY score and five subunits larger than 35 kDa. All undetected subunits were either larger than 35 kDa or had a positive GRAVY score (**Fig. 7c**). This observation is consistent with the analytical challenges associated with intact protein MS, particularly the limited solubility of hydrophobic proteins and the decrease in signal-to-noise ratio with increasing protein molecular mass, partly due to the distribution of ion signals across multiple charge states.^47,48^

**Figure 7.**
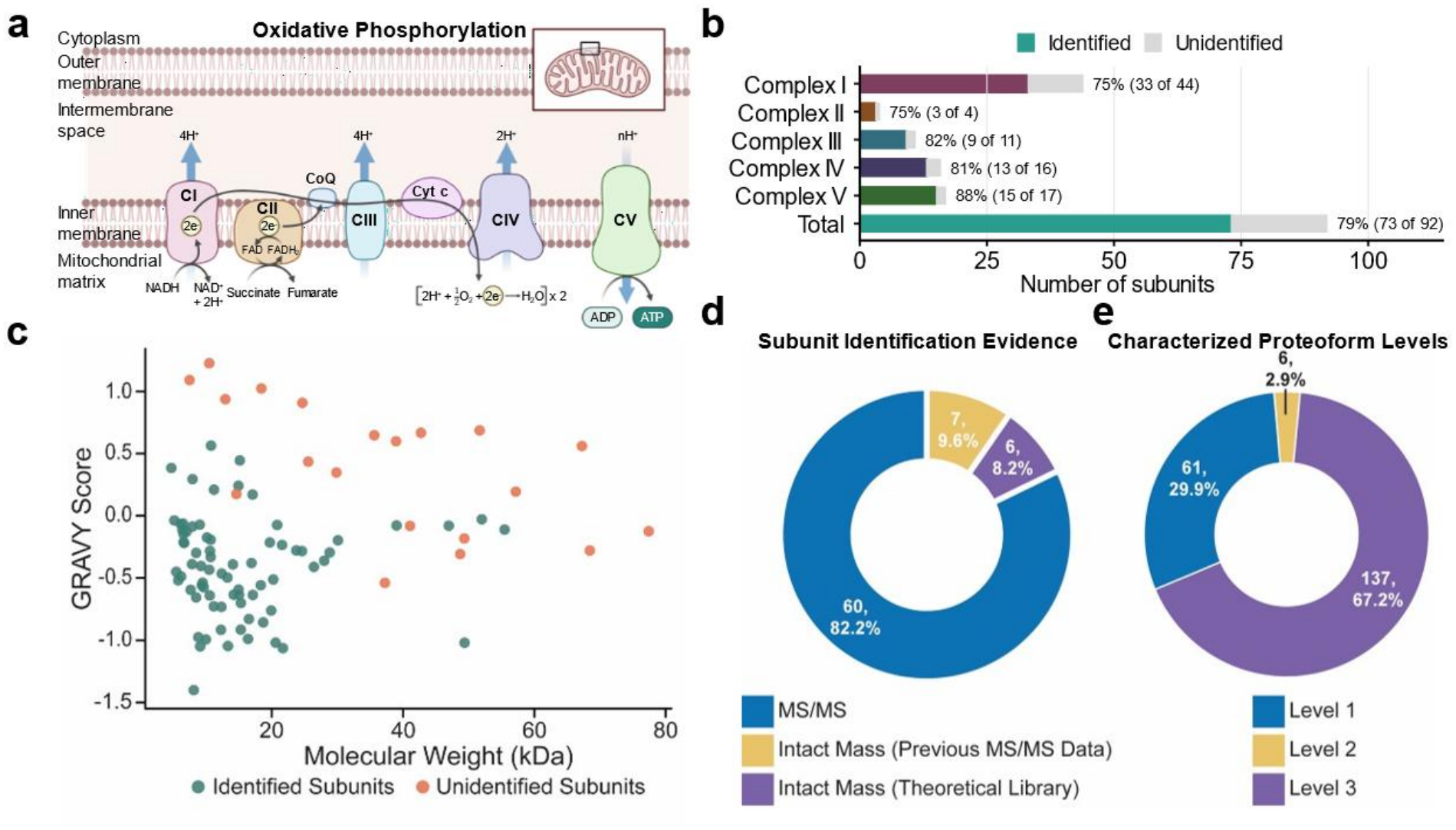
Summary of OXPHOS Complexes Subunit Coverage and Proteoform Characterization. **(a)** Schematic representing ATP synthesis through oxidative phosphorylation mediated by the five OXPHOS complexes. **(b)** Number and percentage of the subunits detected within each OXPHOS complex detected by our TDP method. **(c)** Positive and negative GRAVY scores indicate overall hydrophobicity and hydrophilicity, respectively. **(d)** Categories of identification evidence for the detected OXPHOS subunits. MS/MS denotes identifications obtained through automated TopPIC searches and/or manual MS/MS fragment validation. Previous MS/MS data denotes intact-mass matching to previously published MS/MS-characterized proteoforms, whereas theoretical library denotes intact-mass matching to theoretical masses calculated from UniProt-annotated protein sequences and PTMs. **(e)** Proteoform level classification for each characterized OXPHOS proteoform. Level 1 indicates Sequence defined; Gene identified; PTMs localized; PTMs identified, level 2 indicates PTMs identified; Sequence defined; Gene identified, and level 3 indicates Sequence defined; Gene identified.

OXPHOS subunits were identified by three categories of identification evidence. First, MS/MS from DDA identified 82.2% (60 of 73) of the detected subunits using automated TopPIC searches,^28^ manual fragment validation in MASH Native,^27^ or both (**Fig. 7d, Supplemental Table S5**). Notably, the 60 MS/MS-identified subunits included all five detected subunits with molecular masses greater than 35 kDa (**Supplemental Figs. S10, S12-S13, S17-S18**). Second, for subunits not fragmented in any sample, likely due to a low relative intensity or coelution with more readily ionized proteins, we used intact mass matching with mass errors below 20 ppm for detection and putative identification. Of the detected subunits, 9.6% (7 of 73) were putatively identified by matching their intact masses to a library of previously published MS/MS-characterized proteoforms from human cardiac tissue (**Fig. 7d, Supplemental Tables S5, S6**). These assignments have higher confidence than those based solely on theoretical mass matching because they are supported by previous MS/MS-based identifications. Third, the remaining six subunits (8.2%) were detected and putatively identified by matching their intact masses to a theoretical library generated from UniProt-annotated protein sequences and PTMs, representing the lowest-confidence subunit identifications (**Fig. 7d, Supplemental Table S5**).

A total of 397 OXPHOS proteoforms were detected, of which 204 were characterized with MS/MS or intact mass matching (**Supplemental Tables S7, S8**). Across all five OXPHOS complexes, we observed extensive proteoform diversity arising from differential N-terminal processing, diverse PTMs, and putative amino acid substitutions. N-terminal processing included alternative MTS cleavage, initiator methionine excision or retention, N-terminal acetylation, pyroglutamate formation, and retention of N-fMet. In addition to canonical PTMs, including acetylation, methylation, succinylation, and phosphorylation, we detected proteoforms with specialized modifications, such as N-terminal myristoylation, 4′-phosphopantetheinylation with an attached acyl chain on the acyl carrier protein of Complex I, and covalent heme attachment to cytochrome *c₁* of Complex III. Notably, several characterized proteoforms differed from existing UniProt annotations or have not been previously reported by TDP.

Varying levels of oxidation were also observed across OXPHOS subunits. Given that the OXPHOS system is a major source of mitochondrial ROS,^49^ these oxidative modifications may occur endogenously, although oxidation artifacts introduced during sample preparation cannot be excluded. Interestingly, several subunits, including Complex I FeS proteins 6 and 8, subunits α9 and β10, Complex II subunit D, and Complex III subunit 2 and mature Rieske protein, exhibited a +32 Da mass shift without a detectable +16 Da intermediate. This mass shift is consistent with the formation of N-formylkynurenine, an oxidative modification of tryptophan previously reported in cardiac mitochondrial proteins involved in redox metabolism.^50,51^ However, other oxidative modifications, including two independent mono-oxidation events, cannot be completely excluded. Additionally, despite the use of 5 mM TCEP during sample preparation, several subunits exhibited mass shifts consistent with intact disulfide bonds previously annotated in UniProt or reported previously^52^ (**Supplemental Table S7**).

To systematically describe the extent of proteoform characterization, we employed the five-level proteoform identification classification system which considers four sources of ambiguity: gene of origin, amino acid sequence, PTM identity, and PTM localization.^53^ Level 1 represents unambiguous identification across all four categories, whereas levels 2, 3, 4, and 5 represent increasing degrees of ambiguity in one, two, three, and four categories, respectively. Among the 204 characterized proteoforms, 61 (29.9%) were classified as level 1, 6 (2.9%) as level 2, and 137 (67.2%) as level 3 (**Fig. 7e**, **Supplemental Table S7**). A list of characterized proteoforms and their respective proteoform identification levels,^53^ including oxidation-related mass shifts, is provided in **Supplemental Table S7**.The remaining 193 OXPHOS proteoforms are classified as level 4 with putative assignment to their respective OXPHOS subunits but ambiguity in amino acid sequence, PTM identity, and PTM localization (**Supplemental Table S8**).

## Discussion

Cardiac mitochondria rely on the OXPHOS system to generate ATP for heart contraction.^1,6,54^ A proteoform-level characterization of the OXPHOS subunits is necessary for the complete understanding of energy production in the heart, yet the proteoform landscape of the OXPHOS subunits has not been characterized in isolated human cardiac mitochondria. To address this, we established a streamlined 1D LC-MS/MS TDP workflow combined with mitochondrial isolation from human heart tissue and achieved high quality separation and identification of the OXPHOS subunits with extensive characterization of their proteoforms. We detected 73 of the 92 (79%) OXPHOS subunits, of which 82.2% were identified by MS/MS, and the remainder were detected and putatively identified by intact mass matching. In total, we detected 397 OXPHOS proteoforms, including subunits with unique modifications, such as ACP carrying a +566 Da 4’-PP with a C14 3-ketoacyl-chain and cytochrome c1 heme protein with a +615 Da *c*-type heme group attached. Many modified proteoforms exhibited relatively low signal intensities, limiting their selection for online LC-MS/MS fragmentation using DDA. Nevertheless, the combination of MS/MS and intact-mass matching substantially increased the depth of proteoform characterization.

Previous studies have investigated the mitochondrial proteome with top-down proteomics.^22,23,38,55–58^ Catherman *et al.* employed GELFrEE coupled with LC-MS/MS to achieve approximately 46% coverage of OXPHOS subunits using 400 µg of protein from enriched mitochondrial fractions of HeLa S3 cells.^22^ In an earlier large-scale study, the same group employed orthogonal isoelectric focusing in addition to GELFrEE to achieve approximately 78% coverage of OXPHOS subunits from 3 mg of starting protein from human H1299 cells.^55^ Additionally, Schaffer *et al*. achieved 58% of the OXPHOS subunits from C2C12 myoblasts and myotubes using GELFrEE prefractionation combined with top-down and intact mass analysis.^56^ Recently, Ramirez-Sagredo *et al.*, whose mitochondrial isolation and lysis we adapted, achieved ∼30% of the OXPHOS subunits from murine hearts using mitochondrial isolation followed by 1D-LC-MS/MS and quantified age-related changes in mitochondrial proteoforms.^23^ Without mitochondrial isolation, Brown *et al*. and Gao *et al*., achieved 50% and 53% OXPHOS coverage, respectively with the photocleavable surfactant Azo from human cardiac tissue.^57,58^

Brown *et al*. achieved ∼81% OXPHOS coverage in a TDP membrane proteomics study, however, the use of the non-MS-compatible surfactant Triton X-114 necessitated a 2D-LC workflow.^38^ Here, our method incorporates mitochondrial isolation and a streamlined 1D LC-MS/MS approach to achieve deep coverage (79%) of human cardiac OXPHOS subunits. Overall, our method provides a reproducible platform for mitochondrial TDP and enables comprehensive characterization of human cardiac OXPHOS proteoforms.

One of the most notable findings of this study is the extensive heterogeneity of N-terminal processing across OXPHOS subunits. Proteoforms with alternative N-termini were the most common detected proteoforms, including Complex I flavoprotein 3, and subunit α2, and subunit β11, Complex IV subunits 4, 5B, 6A2, and 6C, and Complex V subunits β, γ, k, and F6. Subunit β11 could have its glutamic acid loss at the C-terminus or the N-terminus. Two potential sources of artifactual truncation are unintended tryptic cleavage during mitochondrial isolation and in-source fragmentation during MS analysis. Although trypsin was introduced briefly during the mitochondrial isolation, alternative cleavages after lysine or arginine were not detected suggesting incidental tryptic cleavage did not occur. The peptide bond N-terminal to proline is known to be especially labile in the gas phase,^59^ yet only one proposed cleavage site, associated with the loss of N-terminal alanine in Complex IV subunit 6C, involved such a bond. Moreover, the detection of a proteoform lacking both alanine and proline suggests additional N-terminal processing that cannot be readily explained by preferential cleavage N-terminal to proline alone. The majority of the alternative bond cleavages were between alanine and serine which is a stable peptide bond (**Supplemental Table S9**). This suggests that either the enzymes responsible for N-terminally processing nuclear encoded mitochondrial subunits cytosolically translated have relatively low selectivity at some cleavage sites or there are additional post-import trimming events.

Mitochondrial processing peptidase (MPP) is responsible for the N-terminal MTS cleavage in most pre-proteins translated in the cytosol, with inner membrane peptidase (IMP) and mitochondrial intermediate peptidase (MIP) playing important maturation roles for subgroups of imported mitochondrial proteins.^60^ While MTSs form an α-helix, are positively charged, and typically contain an arginine at position -2 or -3 from the cleavage site, they vary in sequence and length, so there is no ubiquitous motif where peptidases bind and cleave.^60^ Our data are consistent with relatively low peptidase specificity, but post-import mitochondrial aminopeptidases, such as Icp55, could be contributing to N-terminal trimming.^61^ TDP analysis enables observation of such heterogeneity with the analysis of intact proteoforms.

Other alternative N-terminal processing detected in these experiments included incomplete N-terminal acetylation and initiator methionine retention. Complex I subunits β3 and β6 have a proportion of non-acetylated N-termini, whereas Complex III subunit 10, Complex IV subunit 6C, and Complex V subunit e have some retention of the initiator methionine. Complex I subunit C2 has the majority of its N-terminal methionine retained, but a portion of it is cleaved. N-terminal acetylation and N-terminal methionine removal occur cotranslationally, catalyzed by ribosome-associated N-terminal acetyltransferases (NATs) and methionine aminopeptidase (MetAP).^62^ In the cases of these proteins, a fraction of the species likely escaped cotranslational acetylation or methionine removal. Although most detected alternatively processed species are less abundant than the canonical counterparts, it is important to understand their relative abundances given that dysregulation of N-terminal acetylation has been linked to cardiomyopathy,^63^ and that N-terminal sequence heterogeneity can influence protein stability, degradation, and function.^62,64^

Beyond differential N-terminal processing, we observed diverse PTMs across all five OXPHOS complexes. The overall PTM landscape is consistent with previous mitochondrial TDP studies, with acetylation, succinylation, and phosphorylation among the commonly detected PTMs. Several specific modifications are also consistent with previous reports, including N-terminal myristoylation of Complex I subunit β7^22^, hydroxylation of Complex I FeS protein 7, and succinylation of subunit 4, Complex V subunits o and d,^57^ While Catherman *et al*. identified a single and dimethylation on Complex I subunit β3,^55^ our analysis revealed mono-, di-, and trimethylated proteoforms of both N-terminally acetylated and non-acetylated subunit β3, expanding the characterization of its combinatorial PTMs. Furthermore, we assigned the previously reported +28 Da mass shift in Complex V subunit 8^38^ to retention of N-fMet based on MS/MS fragmentation, a modification not reflected in the current UniProt annotation.

Notably, our comprehensive characterization of OXPHOS subunits from human cardiac mitochondria enabled the identification of novel proteoforms, proteoforms not annotated in UniProt, and proteoforms not previously detected by TDP. To our knowledge, the depth of characterization of the alternative N-termini of Complex I flavoprotein 3, α2, β11, C2, Complex IV subunit 6A2, 6C, and Complex V subunit β, γ, k, and F6 have not been described previously. Additionally, the presence of non-acetylated species of β3 and β6 have also yet to be described. Moreover, the methylation of Complex IV subunit 8A, the putative lysine-to-tryptophan substitution (+58 Da) in Complex V subunit b, the succinylation site in subunit d, and the putative methylation of subunit F6 are novel assignments not present in literature. Further, Complex I subunit α6 is detected with the N-terminal methionine removed and an N-terminally acetylated alanine that is not noted in UniProt. Our data indicate that the UniProt annotation of the MTS cleavage site for Complex II subunit C and the retention of N-fMet on Complex V subunit 8 should be revised. Finally, for the first time in an untargeted TDP experiment, we detected all three methylation states of Complex I subunit β3, proposed an ACP bound to a 4’PP with a C14 3-ketoacyl-chain, putatively identified a serine-to-alanine sequence variant detected in subunit Rieske-MTS, detected and differentiated the MTS and mature Rieske proteins, assigned N-fMet on Complex V subunit 8, and detected succinylation in Complex V subunits b and F6. The comprehensive nature of the characterization of OXPHOS subunits demonstrates the power of this streamlined TDP approach.

### Limitations and Future Outlook

While this study demonstrates extensive proteoform characterization of OXPHOS subunits from human cardiac mitochondria, it has limitations. To begin, about 20% of OXPHOS subunits were undetected, including the majority of the mtDNA-encoded subunits. All of the undetected subunits are either hydrophobic, with a GRAVY score > 0, or are larger than 35 kDa, reflecting the challenges of intact protein analysis particularly for the hydrophobic and high-molecular-weight proteins.^18,47,48^ Several previously reported proteoforms were also not detected, including trimethylation on Complex V subunit c and succinylation on subunits γ and ε.^22,55,57^ Improved strategies aimed at the solubilization and extraction of membrane proteins and a size-based separation of the proteome could further increase OXPHOS subunit and proteoform coverage. Additionally, many modified proteoforms and a subset of OXPHOS subunits were assigned solely by intact-mass matching, limiting the confidence of proteoform identification and the ability to unambiguously determine PTM identity and localization. Although untargeted DDA enabled broad proteoform coverage, targeted MS/MS will be needed to further characterize low-abundance proteoforms and resolve ambiguous assignments.

In conclusion, our streamlined TDP workflow enables comprehensive characterization of OXPHOS subunits from human cardiac mitochondria. Using 1D RPLC-MS/MS, we achieved 79% coverage of OXPHOS subunits, including membrane proteins and proteins as large as 55 kDa, with 82.2% of the detected subunits identified by MS/MS. Of the 397 detected OXPHOS proteoforms, 204 were characterized with MS/MS or intact mass matching, revealing diverse PTMs, previously unreported proteoforms, and extensive heterogeneity in N-terminal processing. These findings establish a valuable reference for the proteoform landscape of human cardiac OXPHOS subunits and provide a foundation for investigating mitochondrial proteoform alterations in heart disease.

## Abbreviations

OXPHOS: Oxidative phosphorylation
RPLC: reversed-phase liquid chromatography
MS: mass spectrometry
MTS: mitochondria targeting sequence
PTM: post-translational modification
TDP: top-down proteomics)

## Acknowledgements

We are deeply grateful to the donors and their loved ones for their generous tissue donations. We thank James Anderson and Erin Halpin at the University of Wisconsin Organ and Tissue Donation for coordinating donor heart collection. We also thank the members of the Ge laboratory’s heart collection team for their dedication and efforts. This work was supported in part by the National Institutes of Health (NIH) under grants R01HL109810 (to Y.G.) and R01HL156670 (to S.D.M. and C.C.S.).

