## Supplemental Figures and Tables 1-3 for "Mapping the Proteoform Landscape of Human Cardiac Oxidative Phosphorylation Complexes by Top-Down Proteomics"

### Proteoform Characterization of Human Cardiac Oxidative Phosphorylation Subunits with Top-Down Proteomics

* To whom correspondence may be addressed: Dr. Ying Ge, 8551 WIMR-II, 1111 Highland Ave., Madison, Wisconsin 53705. E-mail: ying.ge@wisc.edu; and Dr. Carmen C. Sucharov, CU Anschutz, Research Complex II, 12700 East 19th Avenue, Mail Stop 8008, Aurora, CO 80045. Email: kika.sucharov@cuanschutz.edu

### Table of Contents

#### Supplemental Figures



Figure S1. Injection triplicates demonstrate instrument reproducibility………………… S4

Figure S2. Loading curve demonstrate instrument linearity and reproducibility………. S5

Figure S3. LC-MS data of biological triplicates demonstrate biological reproducibility. S6

Figure S4. Detected Complex I subunits from human cardiac mitochondria are chromatographically well-resolved…………………………………………………………. S7

Figure S5. Detected Complex II subunits from human cardiac mitochondria are chromatographically well-resolved ………………………………………………………… S8

Figure S6. Detected Complex III subunits from human cardiac mitochondria are chromatographically well-resolved……………………………………………………….… S9

Figure S7. Detected Complex IV subunits from human cardiac mitochondria are chromatographically well-resolved…………………………………………………...…… S10

Figure S8. Detected Complex V subunits from human cardiac mitochondria are chromatographically well-resolved……………………………………………………...… S11

Figure S9. Identification of Acyl Carrier Protein and the proposed structure generating the observed mass shift………………………………………………………………….… S12

Figure S10. Identification of Complex III Subunit 2 with Top-Down Proteomics……... S13

Figure S11. Identification of the associated Subunit Rieske – Mitochondria Targeting Sequence in Complex III…………………………………………………………………… S14

Figure S12. Identification of Complex V Subunit β with Top-Down Proteomics……... S15

Figure S13. Identification of Complex V Subunit α with Top-Down Proteomics…..…. S16

Figure S14. Relative intensities of the unmodified and +58 Da species of Complex V subunit b from all biological replicates……………………………………………………. S17

Figure S15. Identification of a -14 Da mutation in Complex V subunit j………………. S18

Figure S16. Identification of an N-terminal fMet in Complex V subunit 8…………..… S19

Figure S17. Identification of Complex I FeS Protein 2 with Top-Down Proteomics..... S20

Figure S18. Identification of Complex I Subunit α9 with Top-Down Proteomics…..… S21


**Supplemental Tables**


Table S1. DDA MS/MS parameters………………………………………………………. S22

Table S2. Non-failing heart donor information…………………..………………………. S23

Table S3. Bradford assay data from mitochondrial isolation and protein extraction… S24

### Supplemental Figures

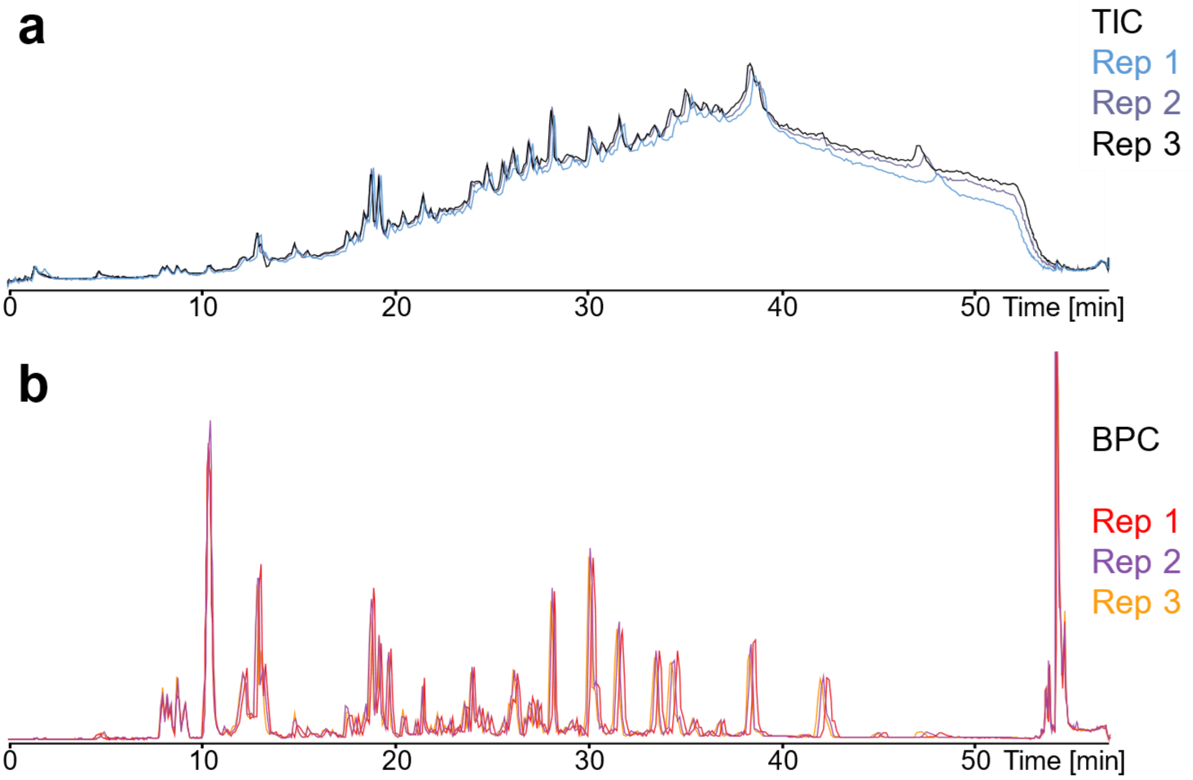



**Figure S1. Injection triplicates demonstrate instrument reproducibility. (a)** Direct TIC and **(b)** BPC overlays of three injection replicates of 3 μg of a mitochondrial protein extract.

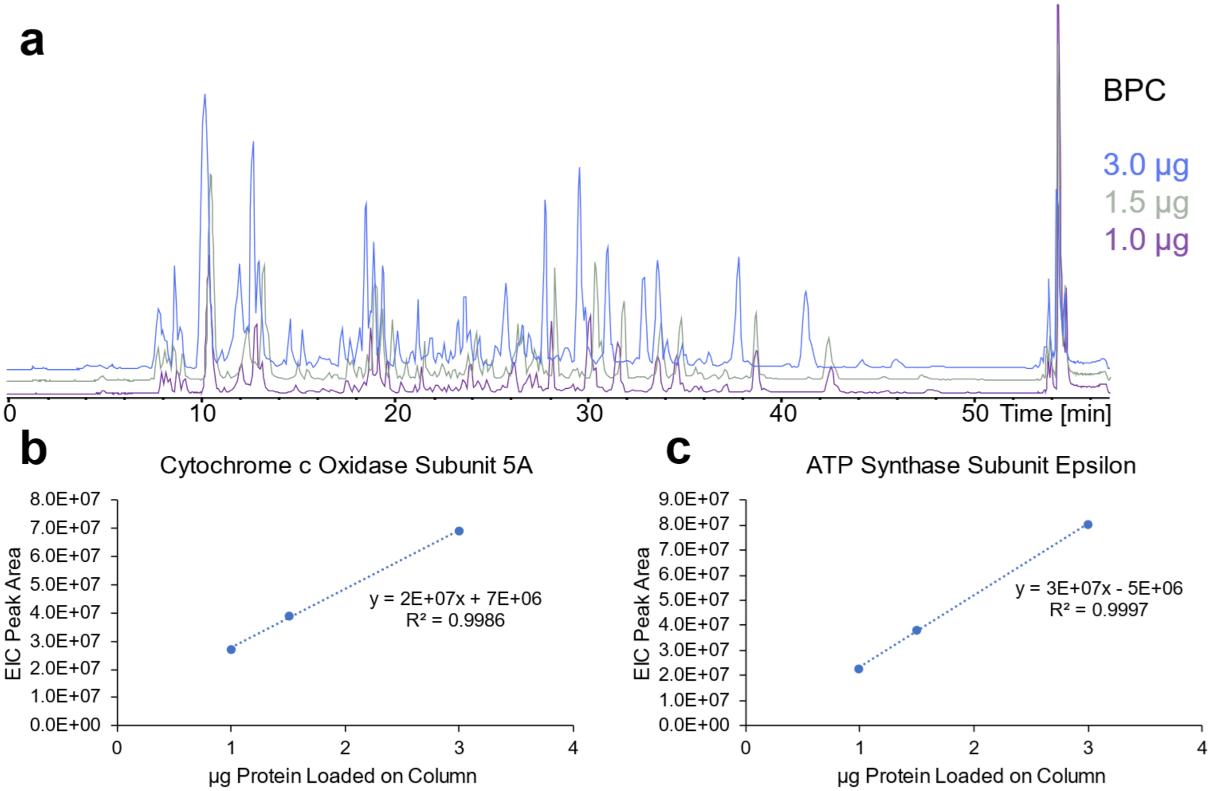



**Figure S2. Loading curve demonstrate instrument linearity and reproducibility. (a)** Stacked BPC overlay of 1.0, 1.5, and 3.0 µg injections of a mitochondrial protein extract. **(b)** Loading curve of cytochrome *c* oxidase subunit 5A and **(c)** ATP synthase subunit epsilon showing linearity to the injection range of 3 µg.

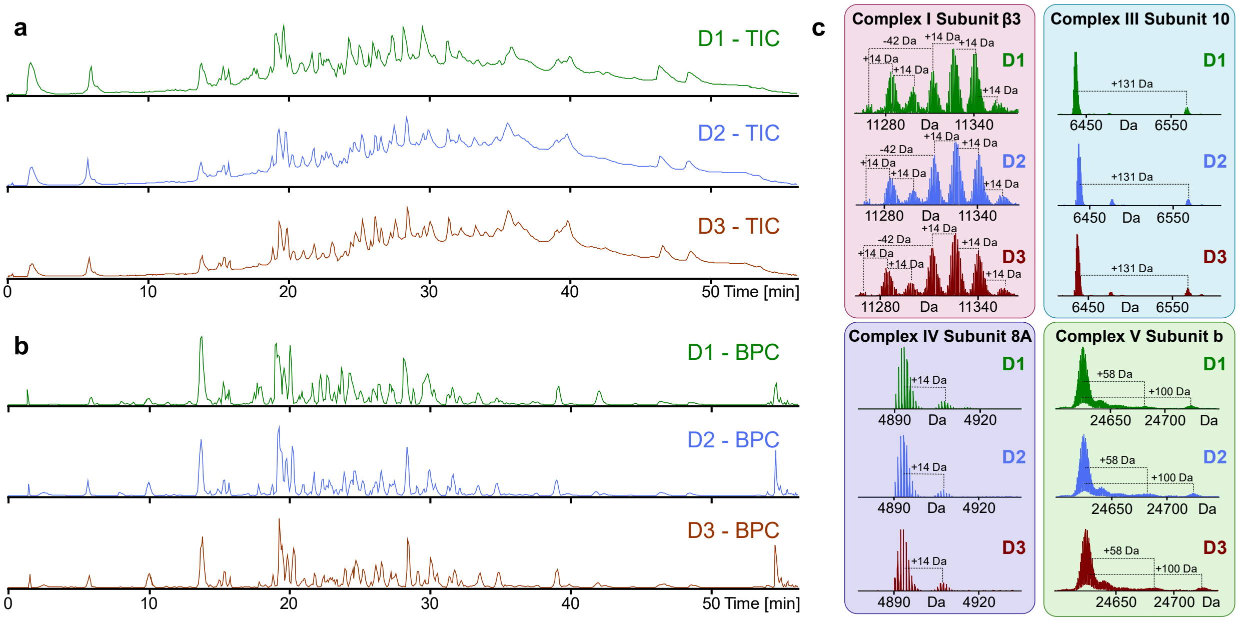



**Figure S3. LC-MS data of biological triplicates demonstrate biological reproducibility. (a)** Stacked TIC and **(b)** BPC overlays of the biological triplicates used in this study show consistent traces across the three donors. **(c)** Overlays of representative subunits from OXPHOS complexes from each donor demonstrating the modifications seen are reproducible in each biological replicate.

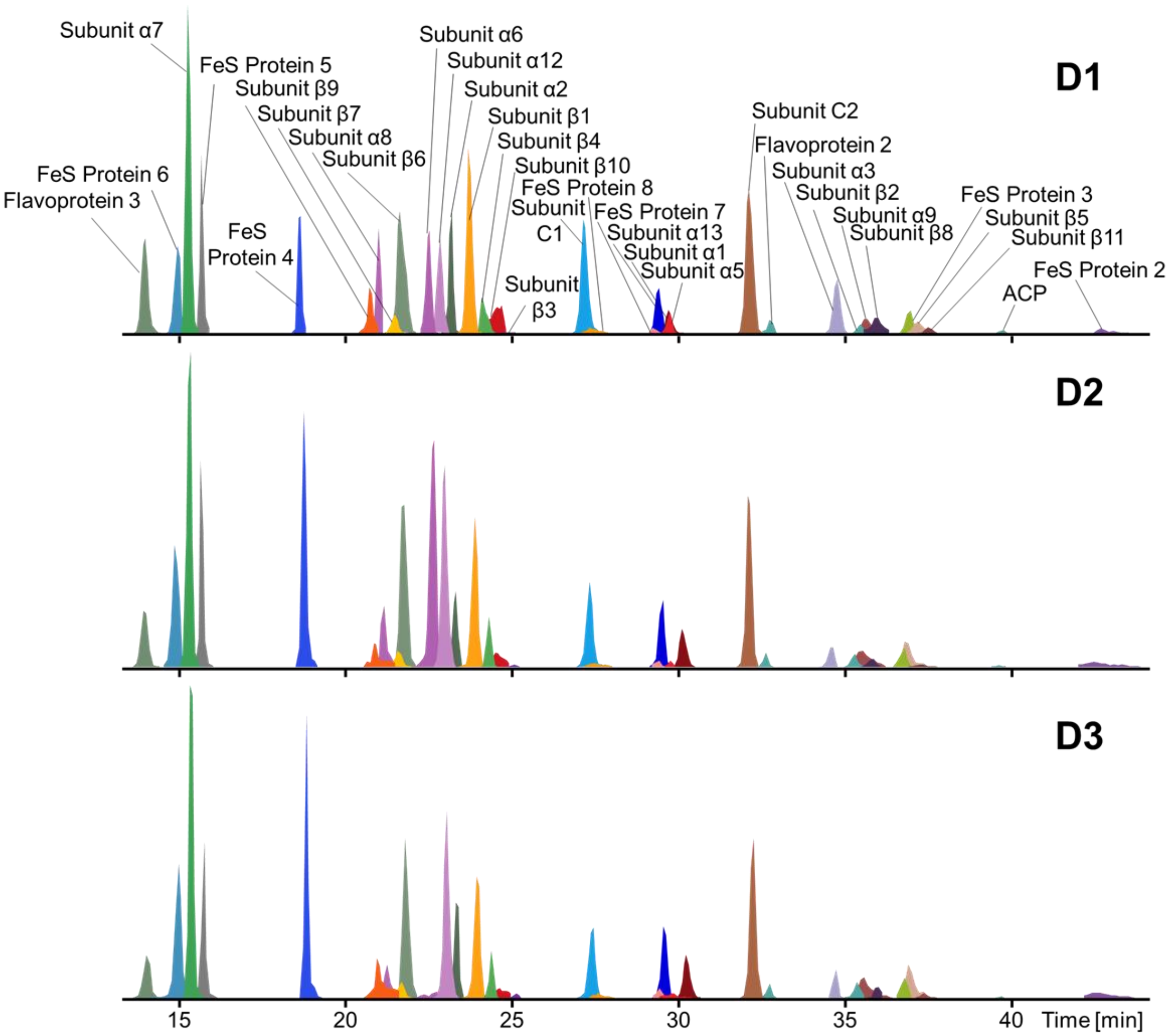


**Figure S4. Detected Complex I subunits from human cardiac mitochondria are chromatographically well-resolved. (a)** EICs of the 3-5 most intense charge states from each subunit are plotted on the same axis and labeled.

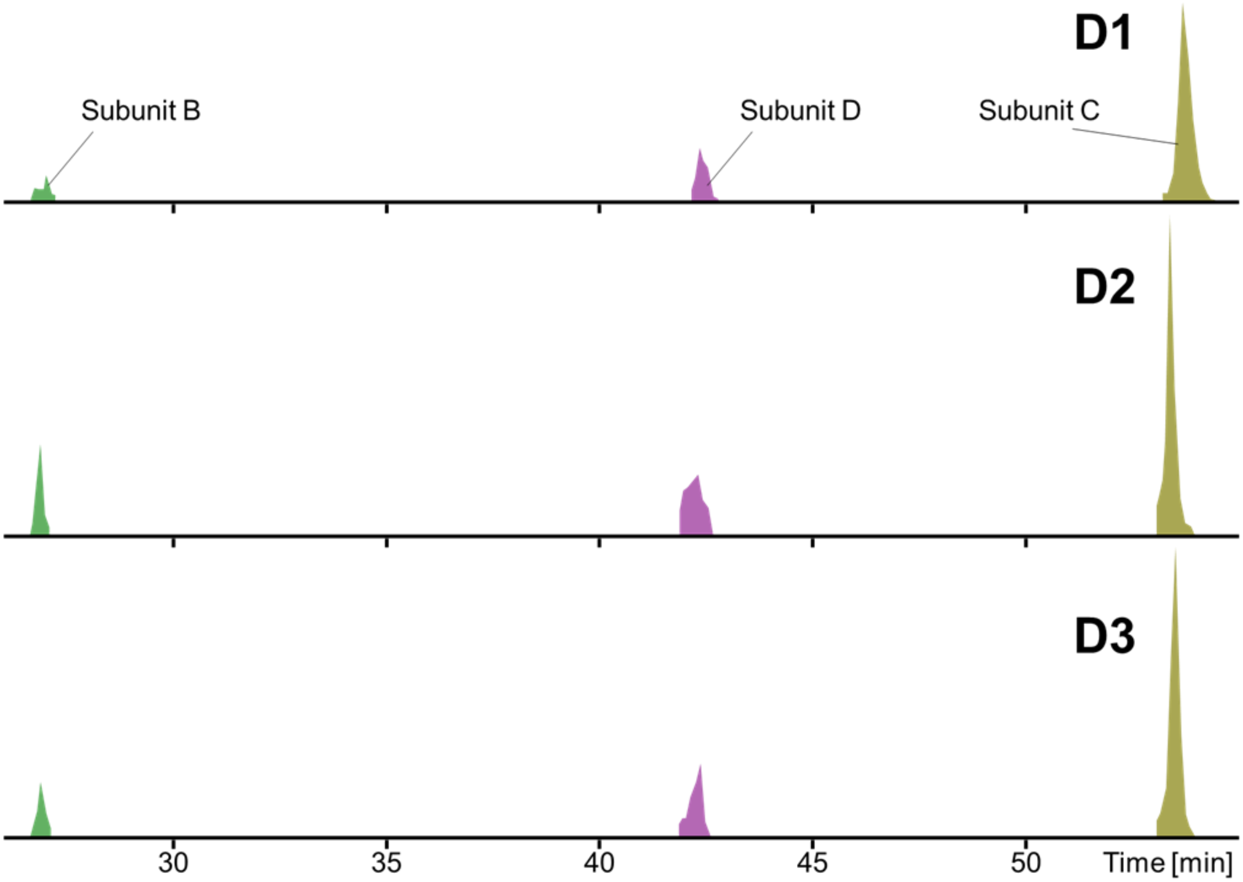


**Figure S5. Detected Complex II subunits from human cardiac mitochondria are chromatographically well-resolved. (a)** EICs of the 3-5 most intense charge states from each subunit are plotted on the same axis and labeled.

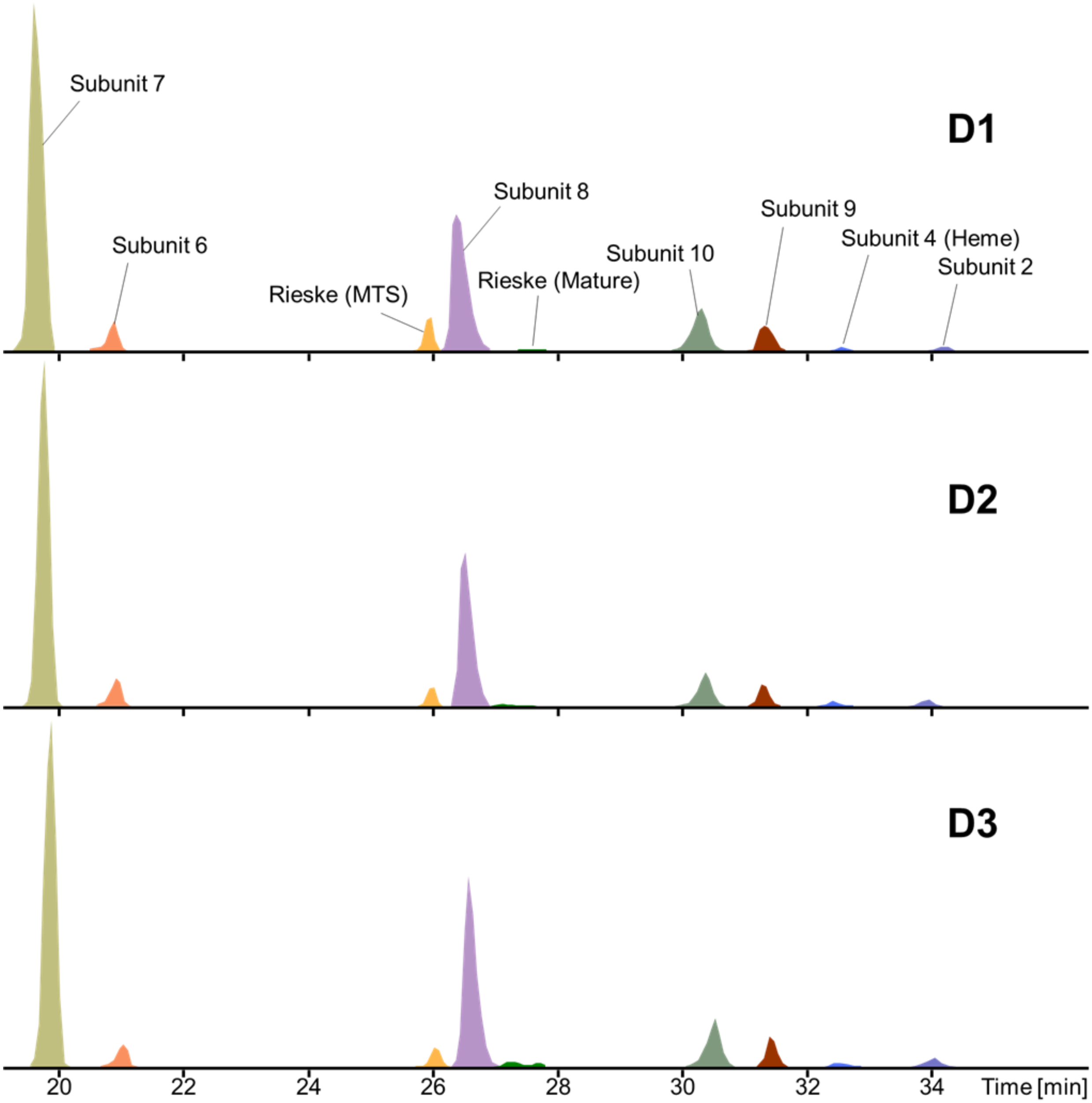


**Figure S6. Detected Complex III subunits from human cardiac mitochondria are chromatographically well-resolved.** EICs of the 3-5 most intense charge states from each subunit are plotted on the same axis and labeled.

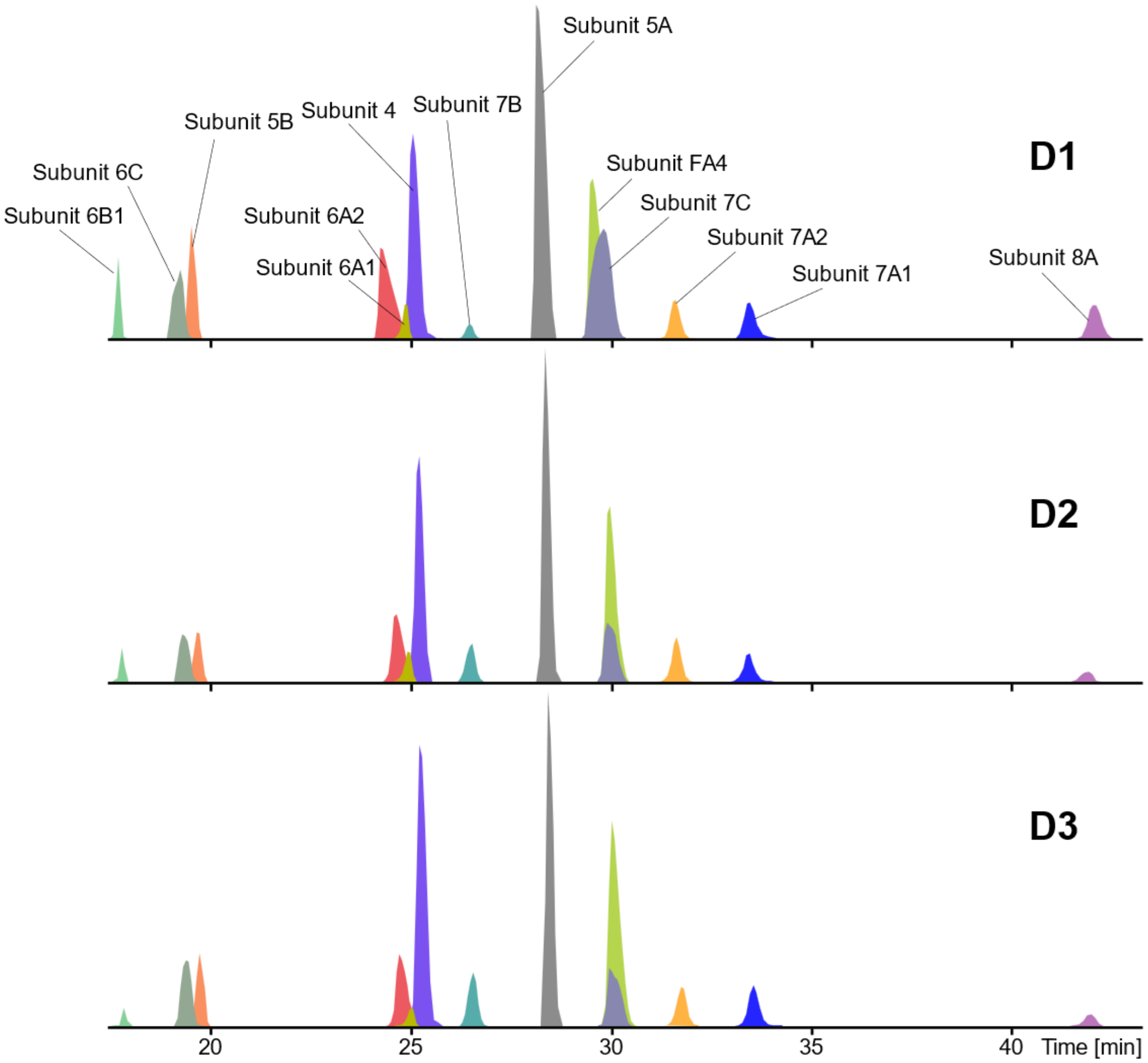


**Figure S7. Detected Complex IV subunits from human cardiac mitochondria are chromatographically well-resolved.** EICs of the 3-5 most intense charge states from each subunit are plotted on the same axis and labeled.

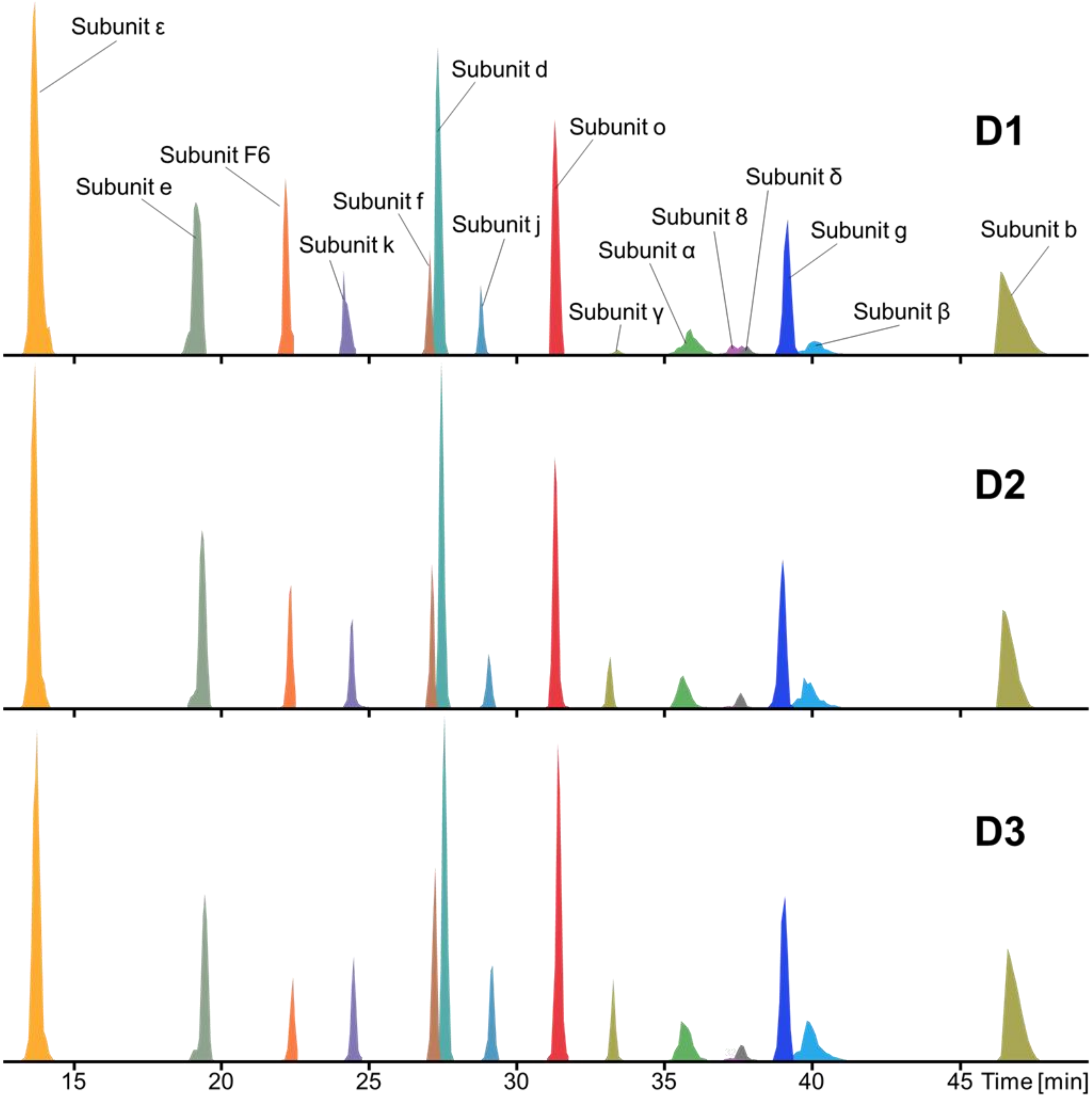



**Figure S8. Detected Complex V subunits from human cardiac mitochondria are chromatographically well-resolved.** EICs of the 3-5 most intense charge states from each subunit are plotted on the same axis and labeled.

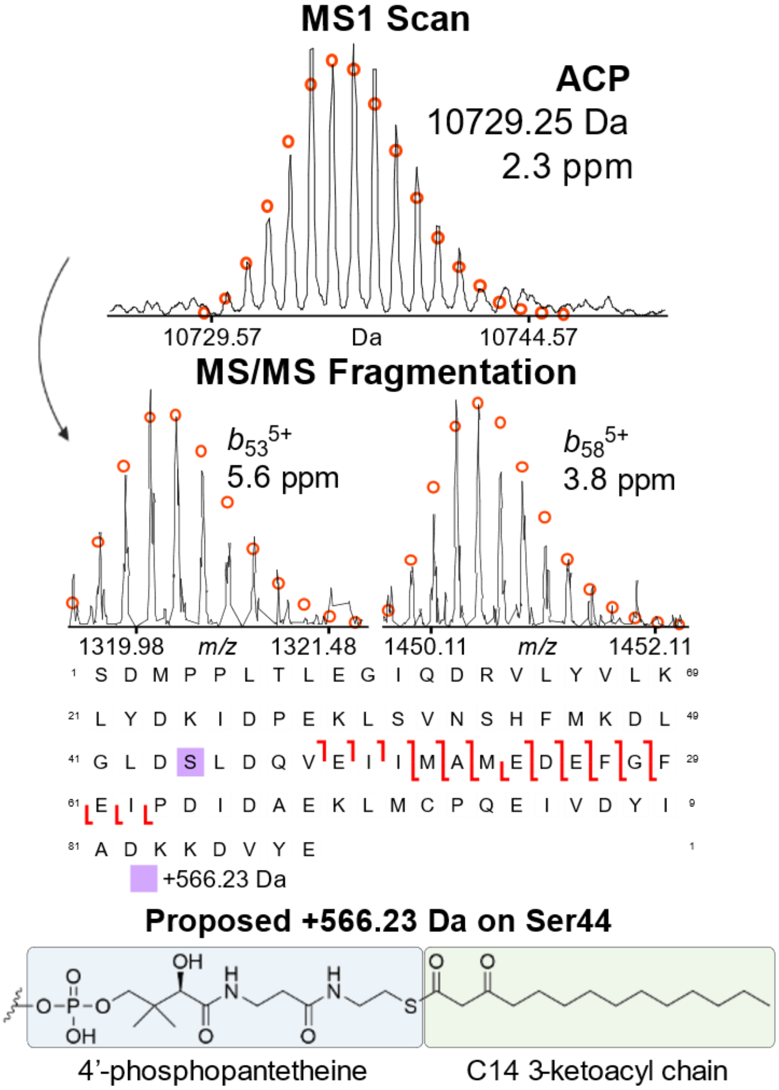


**Figure S9. Identification of acyl carrier protein and the proposed structure generating the observed mass shift.** Ser44 is the known 4’PP site and the C14 3-ketoacyl chain structure has been characterized previously for ACP.[1]

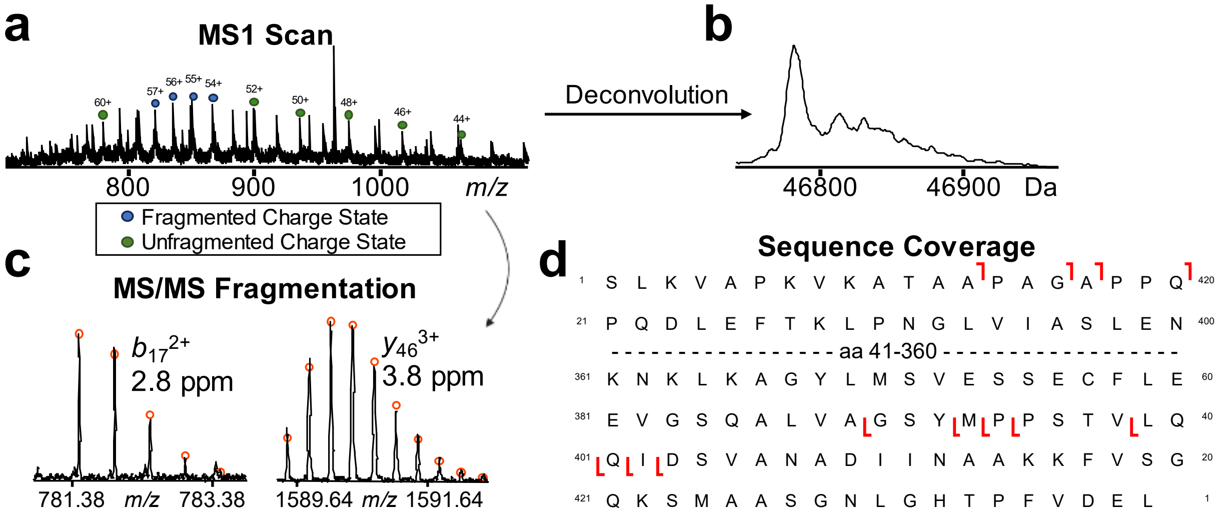


**Figure S10. Identification of Complex III subunit 2 with top-down proteomics.** MS1 scan with fragmented and unfragmented charge states labeled **(a)** and the corresponding deconvoluted MS1 spectrum **(b)** matching the anticipated average intact mass (46784.20 Da). Representative fragment ions **(c)** and the corresponding sequence table **(d)** further support the identification at the MS/MS level.

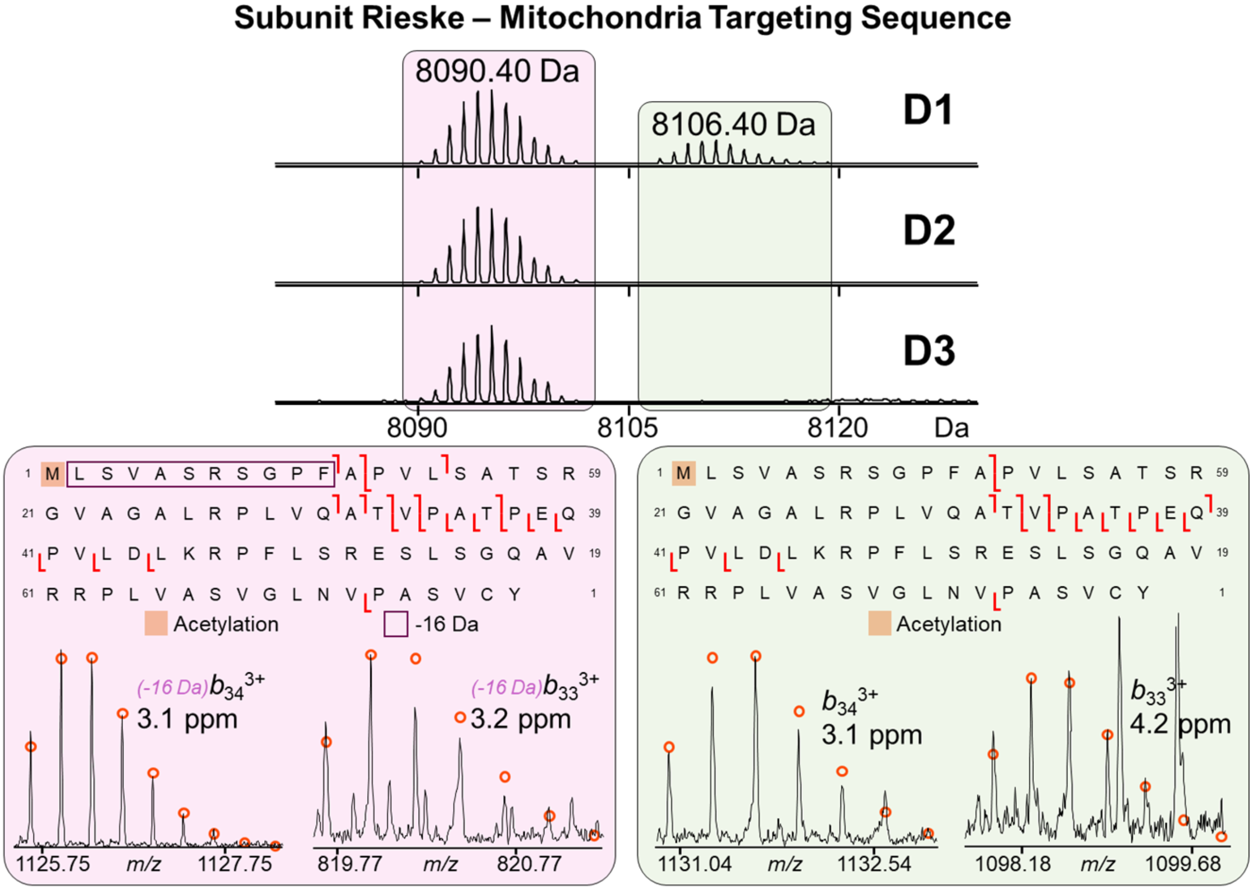


**Figure S11. Identification of the associated subunit rieske – mitochondria targeting sequence in Complex III.** The deconvoluted spectra across the three donors show only one donor (D1) containing a species with a -16 Da modification. This change can be localized to the N-terminal side of the protein, with the most likely explanation being a Ser to Ala mutation.

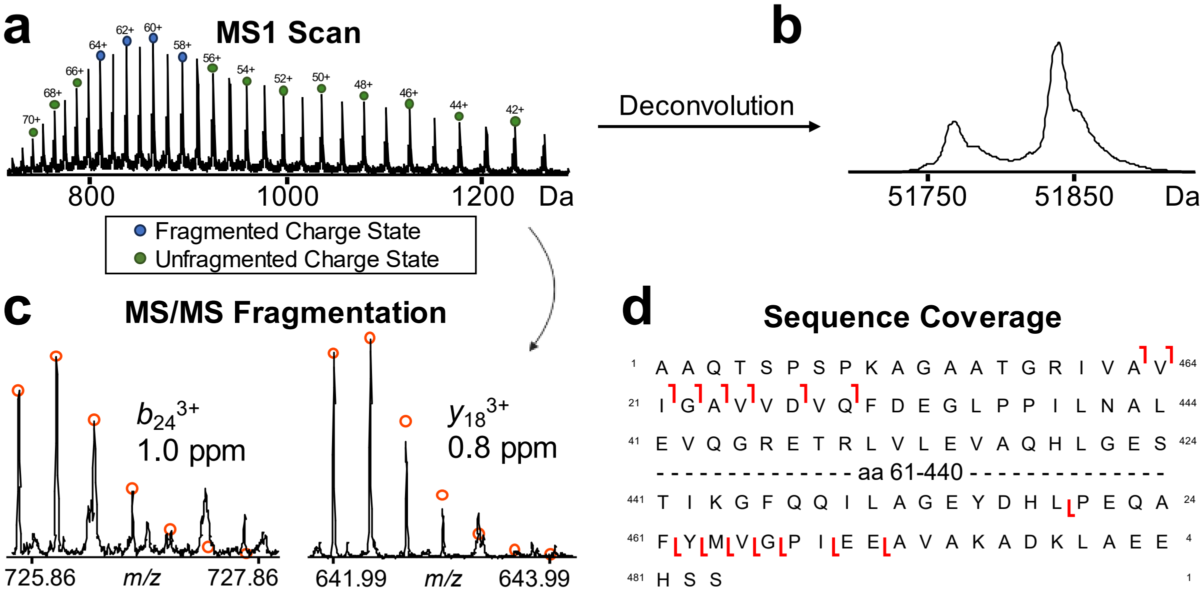


**Figure S12. Identification of Complex V subunit β with top-down proteomics.** MS1 scan with fragmented and unfragmented charge states labeled **(a)** and the corresponding deconvoluted MS1 spectrum **(b)** matching the anticipated average intact masses both with an extra N-terminal alanine (51839.72 Da) and without one (51768.94 Da). Representative fragment ions **(c)** and the corresponding sequence table **(d)** further support the more abundant +N-terminal alanine identification at the MS/MS level.

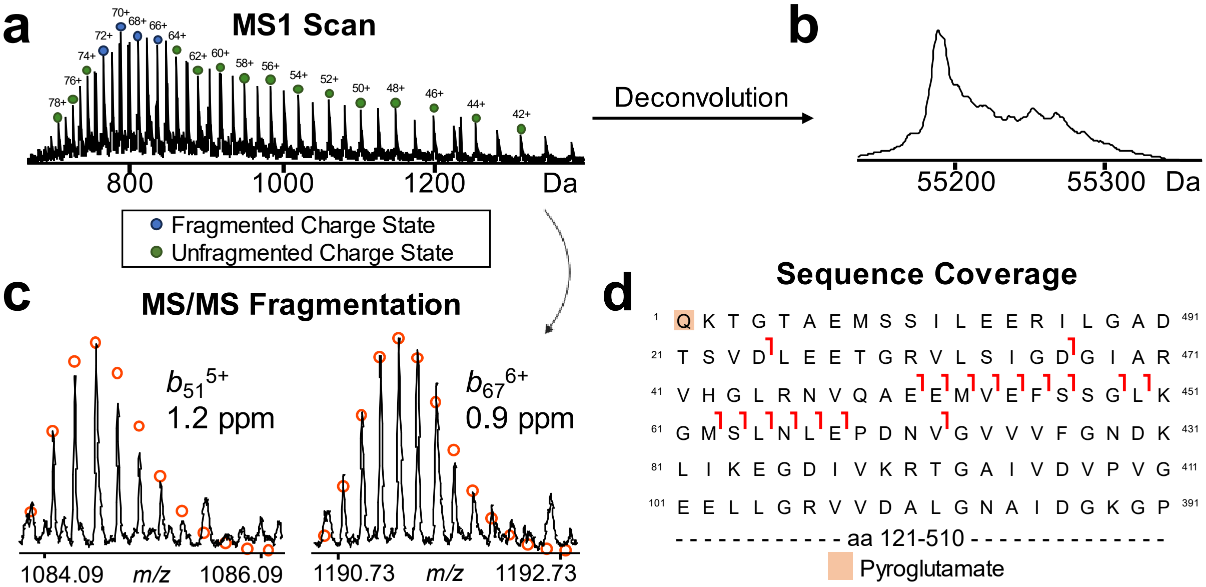



**Figure S13. Identification of Complex V subunit α with top-down proteomics.** MS1 scan with fragmented and unfragmented charge states labeled **(a)** and the corresponding deconvoluted MS1 spectrum **(b)** matching the anticipated average intact mass (55192.12 Da) including the known N-terminal pyroglutamate. Representative fragment ions **(c)** and the corresponding sequence map **(d)** further support the identification at the MS/MS level.

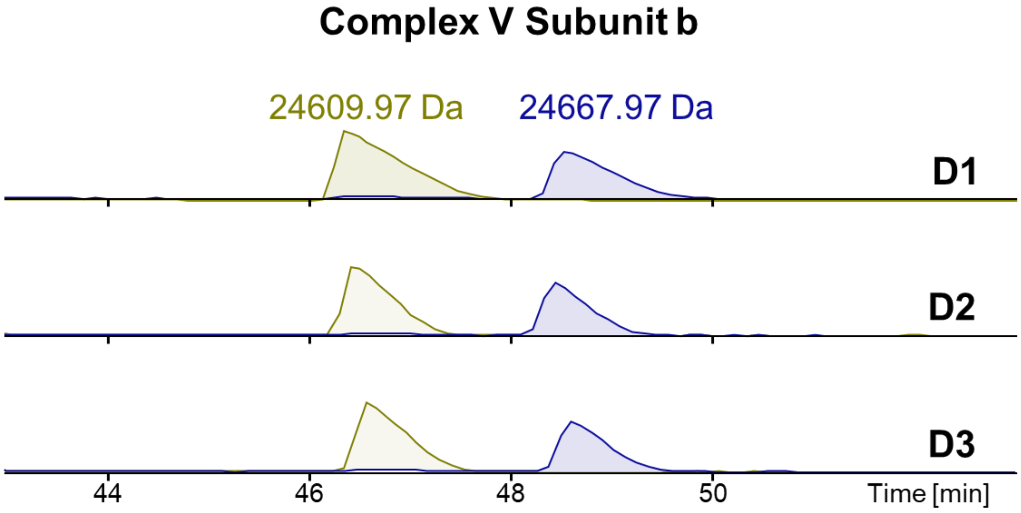


**Figure S14. Relative intensities of the unmodified and +58 Da species of Complex V subunit b from all biological replicates.** EICs were generated with the top five equivalent charge states from each proteoform. Baseline resolution is achieved between the proteoforms.

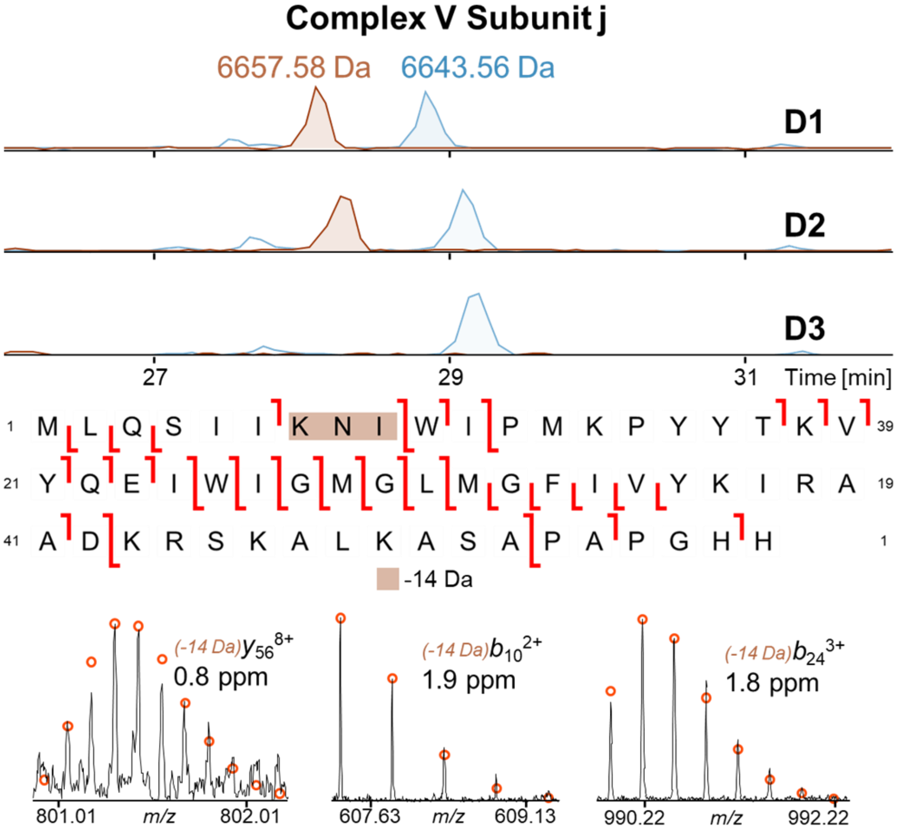


**Figure S15. Identification of a -14 Da variant in Complex V subunit j.** EICs were generated with the top three equivalent charge states from each proteoform. Baseline separation is achieved between the proteoforms, where present. The -14 Da proteoform is only present in donors 1 and 2. High sequence coverage and fragment ion confidence can localize the variant to amino acids 7-9. K7N (-14.05 Da) or I9V (-14.02 Da) are both likely candidates.

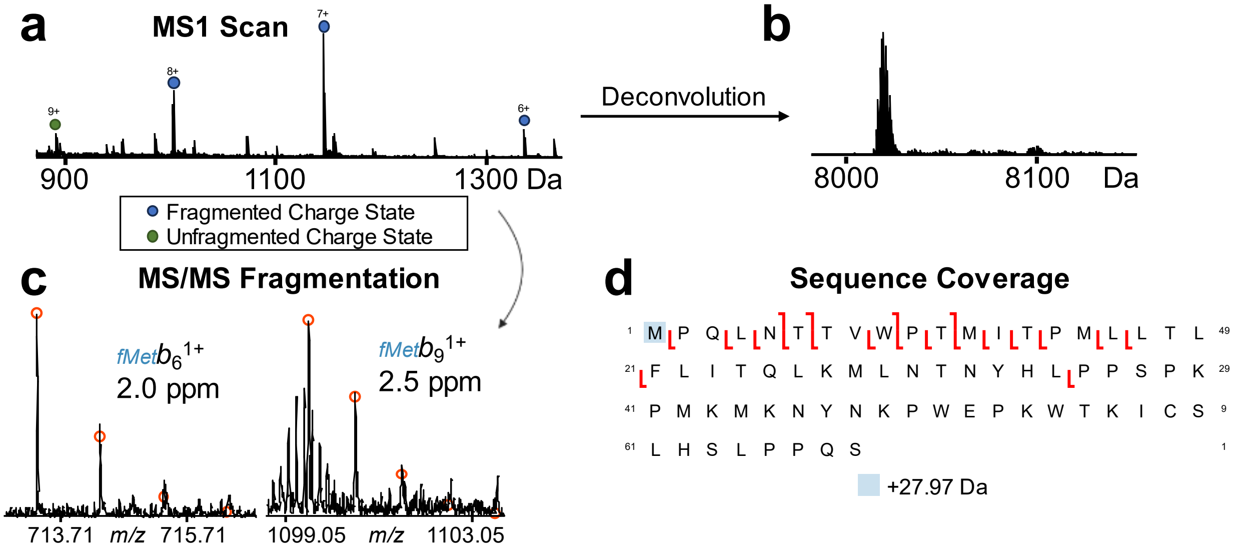


**Figure S16. Identification of an N-terminal fMet in Complex V subunit 8.** MS1 scan with fragmented and unfragmented charge states labeled **(a)** and the corresponding deconvoluted MS1 spectrum **(b)** matching the anticipated average intact mass with fMet (8014.14 Da). Representative fragment ions **(c)** and the corresponding sequence map **(d)** further support the identification with N-terminal fMet at the MS/MS level.

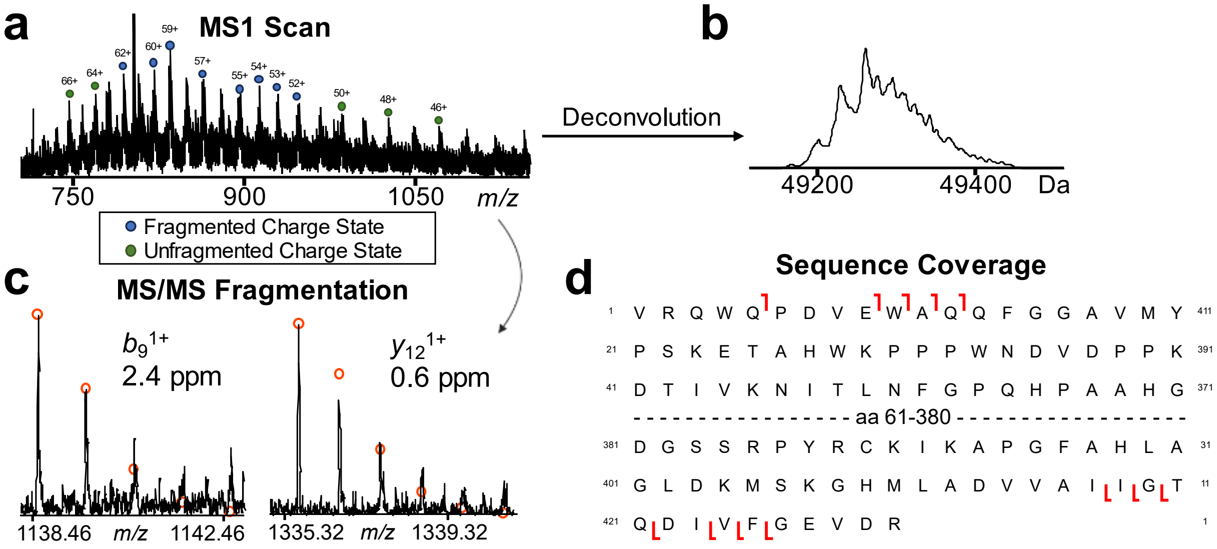


**Figure S17. Identification of Complex I FeS protein 2 with top-down proteomics.** MS1 scan with fragmented and unfragmented charge states labeled **(a)** and the corresponding deconvoluted MS1 spectrum **(b)** matching the anticipated average intact mass (49201.31 Da). Representative fragment ions **(c)** and the corresponding sequence map **(d)** further support the identification at the MS/MS level.

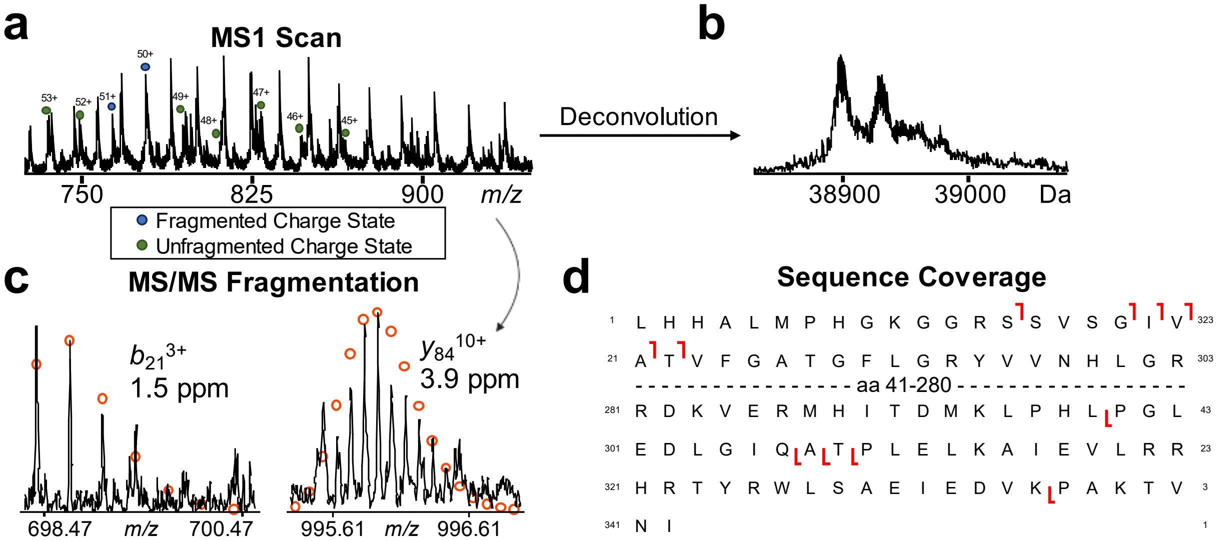



**Figure S18. Identification of Complex I subunit α9 with top-down proteomics.** MS1 scan with fragmented and unfragmented charge states labeled **(a)** and the corresponding deconvoluted MS1 spectrum **(b)** matching the anticipated average intact mass (38875.62 Da). Representative fragment ions **(c)** and the corresponding sequence map **(d)** further support the identification at the MS/MS level.

### Supplemental Tables

| ***m/z*** | **Width** | **Collision (eV)** | **Charge State** |
| --- | --- | --- | --- |
| 500 | 10 | 35 | 1 |
| 500 | 10 | 20 | 8 |
| 500 | 10 | 18 | 15 |
| 1000 | 10 | 24 | 1 |
| 1000 | 10 | 22 | 8 |
| 1000 | 10 | 20 | 15 |
| 1300 | 10 | 37 | 1 |
| 1300 | 10 | 35 | 8 |
| 1300 | 10 | 33 | 15 |
| 2000 | 10 | 45 | 1 |
| 2000 | 10 | 43 | 8 |
| 2000 | 10 | 40 | 15 |

**Table S1. DDA MS/MS parameters.** A fallback charge state of 15 was used.

| Donor # | Sex | Age (years) | BMI ($kg/m^2$) | Race | Cause of death | Comorbidities |
| --- | --- | --- | --- | --- | --- | --- |
| 1 | Female | 58 | 35.5 | White | Intracerebral hemorrhage following gastric surgery | Hypertension; hyperlipidemia; mild mitral valve thickening; depression; gastroesophageal reflux disease |
| 2 | Female | 59 | 23.1 | White | Traumatic head injury | Mitral valve insufficiency |
| 3 | Male | 48 | 34.7 | White | Traumatic brain injury | None reported |

**Table S2. Non-failing heart donor information.** Tissue from the left ventricle was analyzed from each donor

| Donor # | Isolate (µg) | Resolubilized (µg) | % Recovery |
| --- | --- | --- | --- |
| 1 | 197.59 | 44.27 | 22.40 |
| 2 | 136.90 | 63.86 | 46.65 |
| 3 | 133.92 | 82.40 | 61.53 |
| Average | 156.14 | 63.51 | 40.68 |
| Standard Deviation | 35.93 | 19.07 | 19.75 |

**Table S3. Bradford assay data from mitochondrial isolation and protein extraction.** Bradford assays were run on isolated mitochondria (isolate) and the final resolubilized material (resolubilized) to determine the protein content. The mass of protein (µg) is reported after each step with the % recovery from the isolate to resolubilized protein as well.
